# Protease Cleavage-Site Prediction: A Comparative Evaluation of Substrate-Level and Protease-Level Holdout

**DOI:** 10.64898/2026.12.08.772399

**Authors:** Abdullah Bin Murad

## Abstract

Benchmarks of protease cleavage-site predictors typically hold out substrate proteins and report areas under the ROC curve (AUC) approaching 0.9. No previous evaluation we are aware of has quantified generalisation to proteases absent from the training data, although this is the setting in which prediction is most often required. This study quantified both holdout designs on the same data and with the same model, a position-specific scoring matrix of 160 parameters spanning P4–P4′, using cleavage records from MEROPS.

Across five grouping schemes, from a random site-level split to the transitive closure of all substrate homology detectable by MMseqs2, within-protease performance varied by a median of 0.002 AUC. Protease-level holdout changed the same quantity by −0.088 to +0.504 across 42 proteases in 8 families, a median effect 26-fold larger. The difference was not attributable to baseline model capacity, to residual substrate homology, or to training set size. Similarity between protease and family scoring matrices predicted the gap (r = −0.82). With five cleavage sites, mean absolute error was 0.090 AUC. On identical folds, the matrix had higher AUC and lower average precision than a retrained ESM-2 token classifier for all four proteases tested.

## 1. Introduction

Proteolysis is an irreversible and site-specific process, so the position of a cleavage event is as consequential as its occurrence. Matrix metallopeptidases remodel the extracellular matrix during tumour invasion,^1^ caspases execute apoptosis through a small set of recognition motifs,^2^ and viral proteases process polyproteins at defined junctions. Proteases are correspondingly prominent therapeutic targets, although the class has proved less tractable than that implies, since more than thirty enzymes across three mechanistic classes exert tumour-suppressive rather than tumour-promoting effects.^3^ Prediction of protease-specific cleavage sites from substrate sequence has consequently been an active area of method development for two decades. Li and Song assessed nineteen methods in terms of their underlying algorithm, calculated features, performance evaluation and software usability, using an independent test set of 3,641 cleavage sites specific to ten proteases.^4^

The methods assessed span score-based approaches such as GraBCas,^5^ specificity models constructed from experimental data such as PoPS,^6^ feature-based machine learning including PROSPER^7^ and iProt-Sub,^8^ and, more recently, convolutional^9^ and language model architectures. Individual enzymes have attracted dedicated predictors: caspases and granzyme B,^10,11^ together with a database of predicted substrates;^12^ the proteasome, through neural networks trained on digestion and MHC ligand data;^13,14^ HIV-1 protease, under positive-unlabelled learning;^15^ and the calpains.^16^ A recent review surveys the shift toward deep learning across these systems.^17^

Both reviews enumerate the open problems of the field. The 2019 benchmark identifies ensemble learning, deep learning, positive-unlabelled learning and parallel and distributed computing; the 2026 review identifies data quality and standardisation, multimodal feature integration and model interpretability.^4,17^ Neither identifies the evaluation design itself as a limitation. The question of what is held out has been treated as settled, and what is held out is the substrate protein.

This is not attributable to a lack of interest in cross-protease generalisation. The 2026 review proposes transfer learning as the mechanism by which models trained on extensively studied protease systems might be adapted to less-studied ones, and identifies the obstacle correctly, namely that protease families exhibit distinct substrate preferences, which it describes as a major challenge for generalizable models.^17^ The transfer-learning studies it cites nevertheless operate within a single protease, comprising an evolutionary ensemble for HIV-1 protease cleavage sites and separate μ-calpain and m-calpain models reported at AUC 0.913 and 0.907.^17^ Adapting a model between two isoforms of one enzyme differs materially from predicting for a protease the model has not encountered, and the magnitude of that difference has not previously been reported.

The convention is inherited, and well founded. Controlling for sequence homology between training and test proteins is the appropriate reflex in protein–protein interaction prediction, in function transfer and in fold recognition, tasks in which a test protein resembling a training protein constitutes a memorised answer. It is also the canonical instance of the data leakage that the methodology literature has repeatedly found behind inflated reported accuracy in biology,^18,19^ and the reporting standards now being adopted ask for it explicitly.^20,21^ Cleavage-site prediction has observed the convention conscientiously: predictors group by UniProt accession, Procleave adds CD-HIT^22^ clustering at 30% sequence identity together with a temporal independent test,^23^ and PhageScout clusters at 70%.^24^

In practice, however, prediction is more often required for a protease than for a further substrate of a well-characterised one. Orphan peptidases, engineered variants and pathogen enzymes present the same question, namely where in a given proteome the enzyme is likely to cleave. Answering it requires generalisation across proteases rather than across substrates, and no published evaluation we are aware of has measured it.

The omission appears structural rather than inadvertent. Every predictor examined here trains one model per protease, a design evident in the distributed artefacts as well as in the published descriptions. A recent method trains on 29 independent datasets, each corresponding to a specific protease,^25^ and its accompanying repository states the design explicitly: the documentation of its graph-network component reads “A separate model is trained for each protease”, and its token-classifier component implements the same arrangement as a loop over MEROPS identifiers. MPCutter, which reports coverage of 62 proteases, distributes 73 separate checkpoints over a 25-token vocabulary containing no element that identifies the protease.^26^ The summary table of the 2026 review is organised identically, its rows being proteases, each with its own models.^17^ A design of this form provides no position at which a protease-level holdout could be applied. ProsperousPlus states the scaling consequence directly, observing that it becomes impractical to publish predictors for new protease types, and addresses it with a platform on which protease-specific predictors can be constructed.^27^

This study set out to quantify both holdout designs on the same data and with the same model. A minimal baseline was adopted, a position-specific scoring matrix of 160 parameters spanning P4–P4′, because the question concerns the evaluation rather than the model. A weak baseline that reproduces the within-protease performance reported in the literature establishes that such performance does not discriminate between weak and strong models, whereas a weak baseline that fails under protease-level holdout establishes nothing unless stronger models fail likewise. The critical comparison is therefore repeated with frozen protein language model representations and against a published fine-tuned predictor.

## 2. Materials and Methods

### 2.1 Data

Cleavage records were taken from the MEROPS peptidase database^28^ (Substrate_search.txt, retrieved 8 October 2026 from the current_release directory of the EBI FTP site; 108,180 records). The file carries no release designation of its own; its FTP modification time is 2022-11-25, which places it in the 12.4 series, MEROPS 12.4 having been released on 22 October 2021 and 12.5 on 8 September 2023. The timestamp is therefore reported in place of a version number that the file does not state. Substrate sequences were retrieved from UniProt;^29^ 16,590 of 17,898 referenced accessions resolved (92.7%).

The file cannot be parsed line by line. Substrate-name fields contain raw newline characters, and one contains a raw tab, so a line-oriented parse truncates those records and loses them silently. Records were instead delimited by the ‘CLE<digits>’<tab> token that opens each one, which requires no quote handling and cannot be confused by apostrophes inside substrate names; records carrying extra tabs were repaired by right-anchoring the final 21 columns. This yields **91,883** records with a parseable P4–P4′ window at the standard column offset, across 1,147 distinct protease identifiers. One of those, CLE_UNK, labels the 350 records whose protease is not identified; excluding it leaves **1,146** proteases.

A cleavage at position *p* (1-based, *p* = P1) defines the eight-residue window seq[p−4:p+4], spanning P4–P4′. Of the parsed records, 84,841 have an accession, a position, a resolved sequence and a window fitting inside it. A record was used only if that window reconstructs exactly from the UniProt sequence; 1,000 of 84,841 (1.18%) disagree, reflecting isoform or release drift, and were dropped, leaving 83,841 verified records describing **82,287 distinct sites**. MEROPS records the same (protease, accession, position) under several cleavage identifiers, one per supporting reference; counts here are of distinct sites. Records dropped for a failed window were retained as annotations, so a position MEROPS calls a cleavage site is never scored as a negative merely because its window could not be parsed.

MEROPS labels each record by the evidence behind it. Of the 91,883 parsed records, **61,102 are non-physiological, 26,202 physiological and 1,214 synthetic**, with 3,365 unlabelled. Li and Song exclude synthetic substrates and phage-display peptidases from their benchmark;^4^ the analyses here retain all labelled records, because the question is how an evaluation design behaves on the database as distributed rather than on a curated subset of it, and because restricting to physiological records alone would leave several families without a trainable model. The composition is stated so that a reader can weigh it.

Negatives are every position 4 ≤ *p* ≤ len − 4 in a substrate protein carrying no annotation for that protease. Prevalence depends on the analysis and is reported with each: **0.19–1.07%** in the within-protease ladder (axis 1) and **0.52–1.28%** in the comparison against a published predictor (§2.7). The transfer analysis (axis 2) subsamples negatives at 60 per substrate protein for tractability, which raises its prevalence to **1.64–37.46%**. AUC is invariant to this subsampling whereas average precision is not, and the consequence is addressed in §3.2.

### 2.2 Baseline model

The baseline is a position-specific scoring matrix (PSSM) over 8 positions and 20 amino acids, comprising 160 free parameters. The construction is the standard log-odds position-specific matrix of sequence analysis,^30^ whose information-content rendering is the sequence logo.^31,32^ Column *i* holds log[(count + α)/(total + 20α)/bg(a)], with α a pseudocount and bg the amino-acid background frequencies computed from all 16,590 substrate sequences. A window scores as the sum of its eight column entries. α = 1.0 except in the language-model comparison of §2.6, where it is selected on an inner validation split exactly as the probe’s regularisation is; in §2.7 it is fixed at 1.0 and the pseudocount sweep is reported as a sensitivity only.

The background was computed globally rather than within each fold, which permits test-protein composition to contribute to it. The cost of this choice was measured directly: recomputing the background within each fold changes within-protease AUC by a median of 0.0014 (range 0.0004–0.0066), and repeating the entire five-scheme ladder under fold-local backgrounds moves its median spread from 0.00226 to 0.00232. The conclusion of §3.1 therefore does not depend on the choice.

### 2.3 Homology structure

Two constructions were derived from a single all-against-all search performed with MMseqs2.^33^ **Greedy clusters** were obtained with easy-cluster (--min-seq-id 0.3 -c 0.8 --cov-mode 1), giving 8,063 clusters over 16,590 sequences. **Single-linkage components** were obtained by reducing an all-against-all easy-search (-s 7.5 -e 1e-3 --max-seqs 2000; 367,558 hits) to connected components under two edge rules: *comp30*, requiring ≥30% identity over at least half the shorter sequence, and *compE*, requiring E ≤ 10 ³ at any coverage.

The distinction is material because easy-cluster solves a greedy set cover rather than single linkage, so two sequences each ≥30% identical may be assigned to different clusters. Trypsin’s 3,869 substrate proteins fall to 2,438 greedy clusters, 2,059 *comp30* components and 1,503 *compE* components.

### 2.4 Evaluation axes

#### Axis 1, within protease

The same positives and negatives are partitioned five ways in increasing strictness: S0 random over sites; S1 by accession; S2 by greedy cluster; S3 by *comp30* component; S4 by *compE* component. Five folds in every case, assigned round-robin over shuffled groups with a fixed seed. The spread across all five schemes is reported in preference to the value obtained under any single scheme.

#### Axis 2, whole protease held out

Sixty-two proteases carry ≥150 verified sites. Requiring the MEROPS family to contain at least two such members, in the absence of which no family model can be trained, reduces this set to 50, and 42 of these yield both a usable protease-specific model and a family model of ≥100 windows after homology exclusion. These **42 proteases in 8 families** constitute the reported set. For each, a PSSM was trained on every other member of its family and tested on the substrates of the held-out protease, excluding training proteins whose greedy cluster representative was shared with the test set. Negatives were subsampled at 60 per substrate protein (§2.1). The *transfer gap* is defined as protease-specific AUC minus family-trained AUC. Because greedy clustering is not single linkage, every family model was additionally rebuilt with donors excluded that fell in the same *comp30* or *compE* component as any test protein (§3.4).

#### Axis 3, temporal

Train on sites present in MEROPS 12.0 (released 18 September 2017; old_releases/merops120/ on the same FTP site) and test on those added since. Era membership was determined by the triple (protease, accession, position) rather than by cleavage identifier, because a single site recurs under several identifiers and an identifier-based split admits known sites into the test set.

### 2.5 The diagnostic

The *own-vs-family matrix correlation* is the Pearson correlation between the flattened 160-entry protease-specific PSSM and the flattened family-trained PSSM, each position mean-centred. A least-squares line relates it to the transfer gap, assessed by leave-one-out cross-validation and by excluding each family in turn. To establish whether the diagnostic is informative before a protease has accumulated sufficient data for training, it was recomputed from *n* {5, 10, 20, 50, 100, 200, 400} subsampled sites with 25 draws each, and the line is refitted at each sample size.

### 2.6 Protein language models

Frozen ESM-2^34^ embeddings were taken for the eight window positions, **concatenated rather than pooled**, and passed to an L2-regularised logistic probe. Mean-pooling destroys the positional information that a PSSM encodes explicitly and costs up to 0.21 AUC. Regularisation was selected on an inner validation split. Probing a frozen representation in this way is the standard protocol for asking what a protein language model has already encoded, as opposed to what a fine-tuned head can be taught;^35,36^ §3.1 and §3.3 use it for exactly that question. The same cached embeddings support the protein-channel control of §3.1, which additionally reports a matched 160-feature one-hot model with the PSSM’s exact input footprint.

### 2.7 Comparison against a published predictor

A published ESM-2 token classifier^25^ was retrained on the homology-cluster folds used here, under its own protocol. Its repository contains two hyperparameter settings, the main() signature defaults and the __main__ parameter grid, which differ by as much as 0.19 AUC on a single protease and fold. **The better of the two was used for the published tool**, selected on fold 0 under its own label definition and applied to folds 1–4. Since the selection fold also contributes to the reported five-fold mean, this choice confers a small optimistic bias on the published tool, and therefore operates against the result reported here. The label array of the tool is additionally offset by one position relative to its tokens, so every run was performed under both alignments. Comparisons were restricted to positions scored by both methods, and positions that MEROPS annotates without verifying were excluded from both. Differences are reported as means over folds, with a paired protein-level bootstrap for the pooled interval.

### 2.8 Reproducibility

All analyses are deterministic given a fixed seed. Subsample seeds were derived from a CRC-32 of the draw identity rather than from Python’s hash(), which is salted per process. Every numerical claim in this manuscript is re-derived from the result files and checked against the text by code/verify_claims.py, which fails on any disagreement; the suite comprises 219 checks together with a mutation test that confirms it detects introduced errors.

The author used Claude (Anthropic, via Claude Code) to write the analysis code and draft the manuscript. A second AI tool assisted with code review and numerical checks and helped edit the abstract, disclosure statements, data and Supporting Information descriptions, and cover letter.

## 3. Results

### 3.1 The evaluation axis the field controls is worth 0.002 AUC

The baseline reproduces the performance the field reports. Under the substrate-level split of S1, the 14 proteases with the most verified sites give areas under the ROC curve of **0.897 to 0.970** (Table 1), at class priors of 0.19% to 1.07%, with average precision 7.5 to 94.4 times the prior. These values sit in the range reported for published predictors, which is what makes the rest of this paper a statement about the evaluation rather than about the model: a 160-parameter scoring matrix is already at the reported level.

**Table 1.** Within-protease performance of the baseline under substrate-level holdout. The 14 proteases with the most verified sites, under scheme S1 (grouping by UniProt accession). Lift is average precision divided by the class prior.

| protease | MEROPS | sites | prior | AUC | AP | lift |
|---|---|---|---|---|---|---|
| trypsin 1 | S01.151 | 20,631 | 1.07% | 0.961 | 0.142 | 13.3× |
| glutamyl endopeptidase I | S01.269 | 3,934 | 0.64% | 0.957 | 0.108 | 16.7× |
| thermolysin | M04.001 | 3,905 | 0.95% | 0.897 | 0.072 | 7.5× |
| cathepsin S | C01.034 | 2,905 | 0.74% | 0.920 | 0.067 | 9.1× |
| MMP-2 | M10.003 | 2,650 | 0.40% | 0.931 | 0.084 | 21.0× |
| cathepsin L | C01.032 | 2,621 | 0.58% | 0.914 | 0.061 | 10.5× |
| MMP-3 | M10.005 | 2,361 | 0.57% | 0.935 | 0.114 | 20.1× |
| legumain, animal-type | C13.004 | 2,186 | 0.49% | 0.949 | 0.108 | 22.3× |
| cathepsin K | C01.036 | 2,085 | 0.86% | 0.906 | 0.082 | 9.6× |
| peptidyl-Lys metallopeptidase | M35.004 | 1,993 | 0.27% | 0.970 | 0.049 | 18.0× |
| granzyme B | S01.010 | 1,796 | 0.19% | 0.962 | 0.180 | 94.4× |
| signal peptidase complex | XS26.001 | 1,785 | 0.29% | 0.951 | 0.086 | 29.7× |
| cathepsin V | C01.009 | 1,617 | 0.80% | 0.905 | 0.066 | 8.2× |
| cathepsin E | A01.010 | 1,521 | 0.38% | 0.942 | 0.073 | 19.0× |

Across five splitting schemes, ranging from a random split over sites to the transitive closure of every homologous relationship detectable by MMseqs2 at E ≤ 10⁻³, within-protease performance varied by a median of **0.002 AUC**, with a maximum of 0.010 across 14 proteases (Figure 1 plots the 10 of these that also carry a transfer gap). The ordering was highly consistent, the strictest scheme lying at or below the laxest in **14 of 14** proteases, with a one-sided sign test at p ≈ 6×10□□(two-sided, 1.2×10□□). The effect is therefore systematic and reproducible, and its magnitude rather than its statistical significance is what limits its practical consequence.

**Figure 1.**
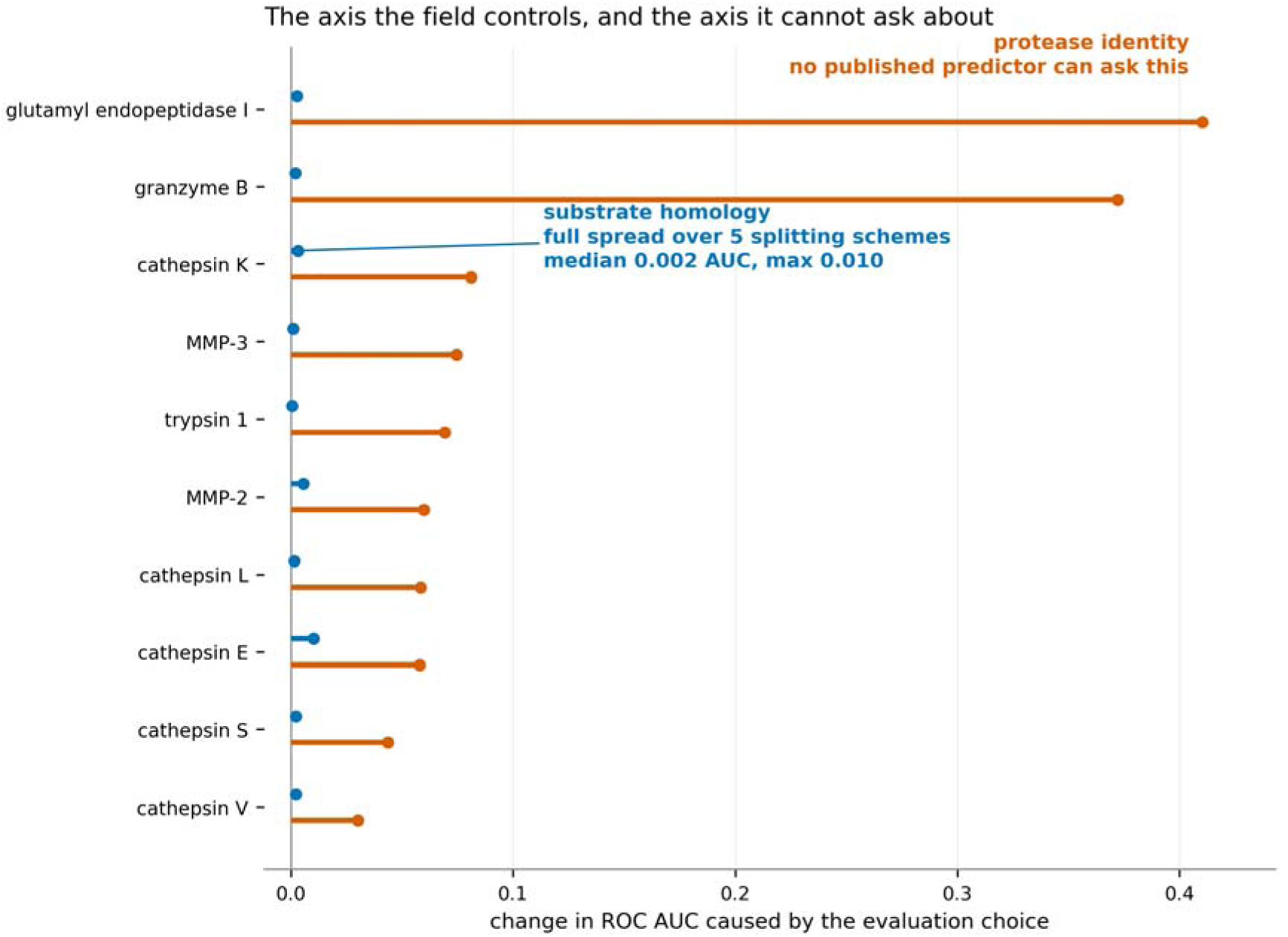
The two evaluation axes, on one scale. For each protease, two bars on one unbroken |ΔAUC| axis: the full spread of within-protease AUC across the five splitting schemes of §2.4 (blue), and the transfer gap when the whole protease is held out (vermillion). The panel shows the **10 proteases that appear in both analyses**, since the ladder was run on the 14 most data-rich proteases and the transfer analysis on 42, so the medians it displays (0.0023 and 0.0645, maximum gap 0.410) are those of the common subset. The full-set figures are a median of 0.002 AUC for the controlled axis (§3.1) against a median of 0.058 and a maximum of 0.504 for the uncontrolled one (§3.2).

Restricting the ladder to the 14 most data-rich proteases is itself a choice, and widening it changes the figure. Repeating the five schemes on all **56** proteases with ≥150 verified sites gives a median spread of **0.0040** and a maximum of **0.1418**, with 18 of 56 above 0.01. The increase is attributable to sample size rather than to leakage: spread correlates negatively with the number of verified sites (Spearman **−0.397**, p = 0.0025), the data-poor half of the proteases giving a median spread of 0.0079 against 0.0026 for the data-rich half, and the six widest ladders all belonging to proteases with fewer than 600 sites. A maximum minus a minimum over five schemes is an upward-biased function of estimator variance, which is the same consideration that §3.1 raises below against reading a ladder spread as leakage. The direction of the effect is unchanged and better supported on the wider set: the strictest scheme lies at or below the laxest in **55 of 56** proteases.

A structural explanation accounts for this result, although the explanation is narrower than it first appears. A cleavage site is a local P4–P4′ motif. Two homologous substrates share an evolutionary history, but a model that has been trained on one of them has not thereby memorised the cleavage position of the other; it has learned a motif that would have been learned from any other substrate carrying it. **Homology leakage requires a channel through which protein identity can reach the prediction, and a model whose only inputs are the eight window residues possesses no such channel.** The limited benefit of homology control in this setting follows directly.

This argument applies to the present baseline and to any model whose inputs are confined to the window. It does **not** apply to most predictors in the field. Procleave combines sequence with structural information,^23^ while PROSPER^7^ and iProt-Sub^8^ encode predicted secondary structure, solvent accessibility and native disorder alongside the local sequence profile, all of which are protein-level descriptors through which a homologous training protein can reach the prediction.

The token classifier evaluated in §3.8 belongs to the latter category. It is a transformer over the whole substrate sequence, so self-attention provides every position with a representation informed by up to 1,022 residues; the comparison reported here acknowledges this implicitly by scoring a position only when it falls within that window. Its folds are grouped by greedy cluster, which §2.3 shows is not the strictest available control, and the absolute values of §3.8 should accordingly be treated as upper bounds on what that architecture would achieve under single-linkage grouping. Identical folds and identical scored positions render the *contrast* paired, which is what §3.8 requires, but they do not render it neutral. If residual homology benefits a protein-aware model more than a window-only model, the greedy-cluster folds favour the tool relative to the scoring matrix, and the two halves of §3.8 inherit this bias in opposite directions: it operates against the AUC finding, which is therefore conservative, and in favour of the average-precision finding, which should be read as an upper bound on the advantage of the tool until §3.8 is repeated under single-linkage grouping. §3.4 quantifies the residual homology that would carry such an effect: under greedy clustering, a median of 22.2% of family training windows remain *comp30*-linked to a test protein. The ladder as applied to the scoring matrix is uninformative about models of this kind, and the scope is stated here rather than generalised past.

The ladder was therefore repeated for a model that does possess the channel. A frozen ESM-2 probe over 5,120 contextual features per window was compared with a 160-feature one-hot control carrying the exact input footprint of the PSSM, under identical data, folds, model class and regularisation-selection rule, implemented in a single code path and differing only in the feature matrix. Across the nine ladder proteases with at least 80% of their substrate proteins in the embedding cache, the probe’s spread exceeds the control’s on **8 of 9**, median **0.0195 against 0.0080**, a ratio of **2.4** (95% CI 1.4–6.1 bootstrapped over proteases; median paired difference +0.0092, CI [+0.0018, +0.0223]; sign test p = 0.039). Taken in isolation, this result is consistent with the protein channel behaving as predicted. **It does not survive the capacity control reported below, and the attribution is withdrawn.**

It does not survive a capacity control. The probe differs from the one-hot control in two respects rather than one, possessing both a protein channel and 5,120 features against 160. A spread is a maximum minus a minimum over five nested schemes and is therefore an upward-biased function of estimator variance, so a higher-dimensional model will exhibit a larger spread in the absence of any channel. A third arm was accordingly constructed with the exact dimension of the probe and **no protein information by construction**, comprising the same 160 one-hot features padded with 4,960 independent Gaussian features drawn per window, such that two windows from the same protein receive independent draws. The three arms are compared in Table 1.

**Table 1.** Homology-ladder spread under three feature sets. Median and maximum spread in within-protease AUC across the five grouping schemes of §2.4, for nine proteases with at least 80% of their substrate proteins in the embedding cache. The three arms share data, folds, model class and regularisation-selection rule, and differ only in the feature matrix.

| arm | features | protein channel | median spread | maximum |
|---|---|---|---|---|
| frozen ESM-2 150M probe | 5,120 | yes | 0.0195 | 0.0364 |
| one-hot | 160 | no | 0.0080 | 0.0195 |
| **one-hot + Gaussian noise** | **5,120** | **no** | **0.0488** | **0.1064** |

The uninformative arm exhibits the **largest** ladder of the three. It exceeds the one-hot control on 8 of 9 proteases (ratio 6.1, median paired difference +0.0450, CI [+0.0010, +0.0980], p = 0.039), whereas the probe exceeds it on only **3 of 9** (ratio 0.40, CI [0.16, 2.65], p = 0.51). The addition of uninformative features to a window-only model therefore multiplies its apparent sensitivity to homology control approximately sixfold while conveying no information about the protein.

The attribution to a protein channel is accordingly withdrawn. The larger ladder of the probe is fully consistent with model capacity and cannot be assigned to the channel under this design, which is the standard applied to the field elsewhere in this paper and must apply equally here. Two conclusions nevertheless survive.

The first is that the result obtained for the scoring matrix is unaffected. The mechanism described above concerns a 160-parameter window-only model, which possesses no channel through which protein identity could travel, and the median of 0.002 AUC is measured on that model.

The second concerns the interpretation of homology ladders generally. **A ladder spread is not a clean measure of leakage for a flexible model.** It increases with capacity irrespective of whether leakage occurs, so a tool reporting a small spread under strict grouping has demonstrated less than it appears to, and one reporting a large spread has not necessarily demonstrated leakage. The comparison requires a dimension-matched uninformative control, and no published evaluation examined here includes one. The present experiment does not establish the true ladder of a protein-aware predictor; it establishes that measuring one requires a control not currently in use.

These findings may be somewhat limited by the choice of probe and sampling. The probe is ESM-2 at 150M parameters rather than a predictor built on the secondary-structure, accessibility and disorder descriptors used by PROSPER and iProt-Sub. Negatives were subsampled at 25 per protein to accommodate the embedding cache, so the absolute AUCs are not comparable with the remainder of §3.1; only the spreads of the three arms are comparable with one another, which is why all three are reported.

### 3.2 Holding out a whole protease moves it by up to 0.504 AUC

Training on the remaining members of a MEROPS family and testing on a held-out protease changed the same quantity by **−0.088 to +0.504** across 42 proteases in 8 families, with a median of +0.058 (Figure 2; Figure 1 places both axes on a single scale for the 10 proteases that appear on each). In 15 of 42 cases the gap exceeded 0.10. The effect is more pronounced in average precision than in AUC: the lift over the class prior fell from a median of **10.5-fold** to **4.8-fold**, and in **13 of 42** cases the family-trained model did not reach 2-fold, which for these proteases leaves no practical margin over the class prior. Two qualifications attach to this statement. The lift was computed under the 60-negative subsample of §2.1, so the prevalence exceeds that of a proteome; AUC is unaffected whereas average precision is not, and the lift ratio should accordingly be read as indicative rather than as a proteome-scale figure. In addition, one of the thirteen, pepsin A, lies close to its ceiling (1/prior = 2.7) rather than failing outright, whereas the remaining twelve have ceilings of 14–44× and represent genuine failures. Protease-specific AUC, family-trained AUC and the gap for all 42 proteases are given in Table S3.

**Figure 2.**
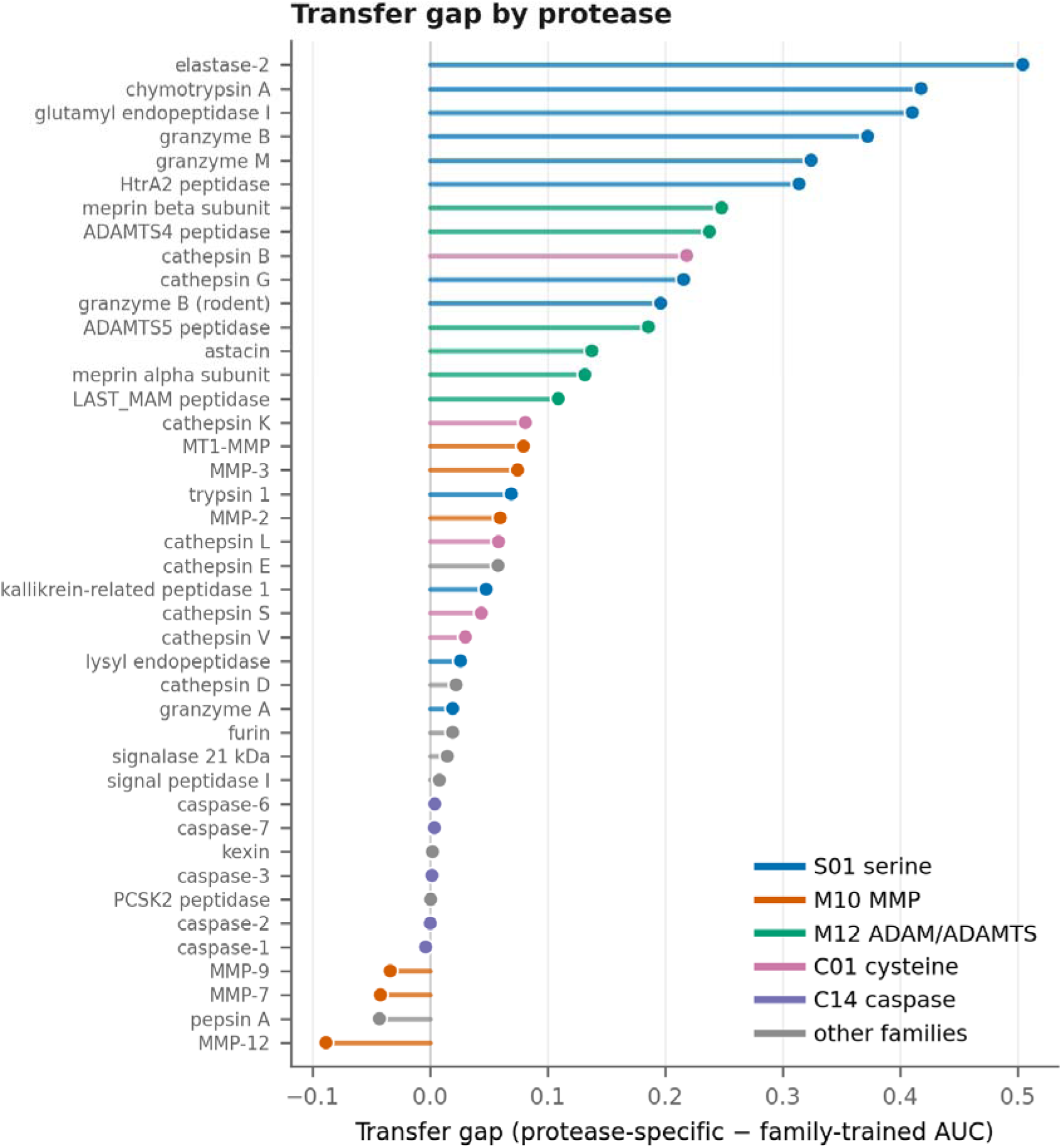
Transfer gap by protease. Protease-specific AUC minus family-trained AUC for each of 42 proteases in 8 families, ordered by gap. Five gaps are negative, family-level data conferring a benefit on data-poor proteases, and three of those five are matrix metallopeptidases.

Two proteases illustrate the mechanism. Glutamyl endopeptidase I attained AUC 0.956 when trained on its own sites and **0.546** when trained on its family. Elastase-2, which carries the largest gap of the 42, fell from 0.864 to **0.359**, below chance: the inherited matrix scores true cleavage sites *below* false ones, because its nearest relative in these data is trypsin and the two enzymes recognise different residues. Neither outcome is visible in the within-protease value that would ordinarily be reported.

Five gaps are negative, and are not attributable to noise. MMP-12 (−0.088), pepsin A (−0.043) and MMP-7 (−0.042) are data-poor proteases for which family-level data confers a genuine benefit. The direction of the effect therefore varies with data availability. What is common to all 42 is that no published evaluation reports this quantity at all.

### 3.3 It is not an artefact of the baseline, nor of training-set size

The most immediate objection to these results is that an eight-column scoring matrix is too weak to support the claim, and it was tested directly. Frozen ESM-2 probes, comprising 5,120 features at 150M parameters and 10,240 at 650M, exhibited transfer losses of the same order, with median transfer gaps of **+0.324** and **+0.311** against the matrix’s **+0.326** on the same four proteases. The agreement is closer at the median than protease by protease, and the exception is reported rather than averaged away: on glutamyl endopeptidase I the probe transfers materially *better*, at **+0.642** (150M) and +0.626 (650M) against the matrix’s **+0.876**, recovering approximately one quarter of the AUC that the matrix gives up. On the other three proteases the two agree to within 0.02. Representation therefore confers a benefit on the single worst case and none elsewhere, which is a weaker claim than equivalence and the one the data support.

These four proteases constitute a restricted control rather than a repetition of §3.2. Embedding every substrate of every family member is computationally expensive, so donors were limited to those already cached, leaving each target between one and three donors rather than its full family. The family models are correspondingly data-starved and the absolute gaps exceed those of §3.2, trypsin reading +0.519 here against +0.069 there. One exception is material, because it concerns the protease that carries the finding: the single donor of glutamyl endopeptidase is trypsin, which supplies **5,939** training positives against 105–220 for the other three. The one case in which the probe performs better is thus the one case to which the data-starvation qualification does not apply. The comparison that carries the argument is therefore **between the matrix and the probe on identical donors**, and not between these gaps and those of §3.2. Even at its best the probe surrenders 0.64 AUC on a protease whose protease-specific model attains 0.965, so representation learning does not rescue transfer and the limitation is not representational. The specificity of a protease is a property of *the protease*, and modelling the substrate recovers no information about an enzyme that the model has not encountered.

A third comparison bears on the same objection from the other direction. Within a protease, where both model classes have adequate data, a frozen ESM-2 probe and the scoring matrix are close to indistinguishable on AUC and separable on average precision. On the four proteases for which embeddings were cached, with the probe’s regularisation and the matrix’s pseudocount each selected on an inner split, the 150M probe attains the higher AUC on 3 of 4 by at most **0.006** (0.9205 against 0.9193 for cathepsin S, 0.9656 against 0.9606 for trypsin, 0.9625 against 0.9561 for glutamyl endopeptidase, and 0.9249 against 0.9283 for MMP-2, where the matrix is ahead), while attaining the higher average precision on **4 of 4** by up to **0.039**. Raising the probe to 650M parameters, a 4.3-fold increase, changes no AUC by more than 0.008.

Two things follow. Within-protease ranking has saturated to the point that 160 parameters and a language model differ by less than 0.01 AUC, which is the evidence for the scope statement in §4.6. And the metric that separates them is average precision, not AUC, on a model pair entirely independent of the published tool compared in §3.8. The divergence reported there is therefore a property of the metrics at this prevalence rather than of that one implementation.

The second objection is data starvation, namely that family models fail because they are trained on less data. The confounding runs in the opposite direction: the correlation between the gap and family training-set size is **+0.557**, so the largest gaps belong to the proteases with the *most* family data. Controlling for this directly on a log□□ scale, since family sizes span two orders of magnitude, the matrix correlation still predicts the gap at partial **r = −0.732** (p = 5.3×10□□, df = 39), whereas no significant partial correlation was found for family size once the matrix correlation was known (partial **r = +0.045**, p = 0.78; on raw counts, −0.042, p = 0.80).

### 3.4 Nor of residual homology on the donor side

The family models described above exclude donor proteins by greedy cluster representative, which constitutes a set cover rather than single linkage. When every family model was rebuilt under the stricter rules, **all 42 proteases** retained some residual homology, with a median of 22.2% of family training windows *comp30*-linked to a test protein and 47.9% *compE*-linked. Removing this residual homology moved the gap by a median of **+0.0021** (comp30) or +0.0031 (compE), which is of the same order as the entire axis-1 ladder. The count of gaps above 0.10 was unchanged at 15/42 under comp30, and the refitted relationship was unaffected (r −0.824 to −0.825). If anything the stricter rule strengthens the result, in that the largest gap increases. The per-protease single-linkage control is given in Table S4 and the family-construction comparison of §3.5 in Table S5.

### 3.5 Even the best single donor leaves most proteases exposed

The family model is a single matrix over the pooled windows of every other member, so that a donor contributing 20,000 sites dominates one contributing 200. Three constructions were compared on identical folds. The pooled construction reached a maximum gap of **+0.505**, which is the same protease and construction as the +0.504 of §3.2 and differs in the fourth decimal because the two runs assign folds independently; this difference indicates the scale of that noise. Weighting each donor equally reached +0.548, and selecting the single best donor *with the answer in hand* reached **+0.244**, with gaps above 0.10 falling from 15 to 9 of 42.

The oracle construction is not available in practice, but it bounds the interpretation: **approximately half of the extreme gap is attributable to pooling a heterogeneous family rather than to protease identity, and approximately half is not.** Even under oracle donor selection, nine proteases still lose more than 0.10 AUC and the median gap falls only from 0.057 to 0.041.

### 3.6 The gap is predictable from five cleavage sites

The magnitude of the gap can be estimated before any model is trained, from the correlation between a protease’s own scoring matrix and that of its family (Figure 3): **r = −0.824**, leave-one-out **Q² = 0.651**, mean absolute error 0.070 AUC. Mechanically the relationship is a statement about the family model, since the correlation predicts family AUC at r = +0.817 and protease-specific AUC at only r = +0.167, and for a linear scorer it approaches an algebraic identity. Two properties nevertheless make it useful. The quantity is obtainable from a small number of protease-specific sites before any model exists, which an AUC is not; and the gap, rather than the family AUC, is the quantity forgone by adopting a family-trained model.

**Figure 3.**
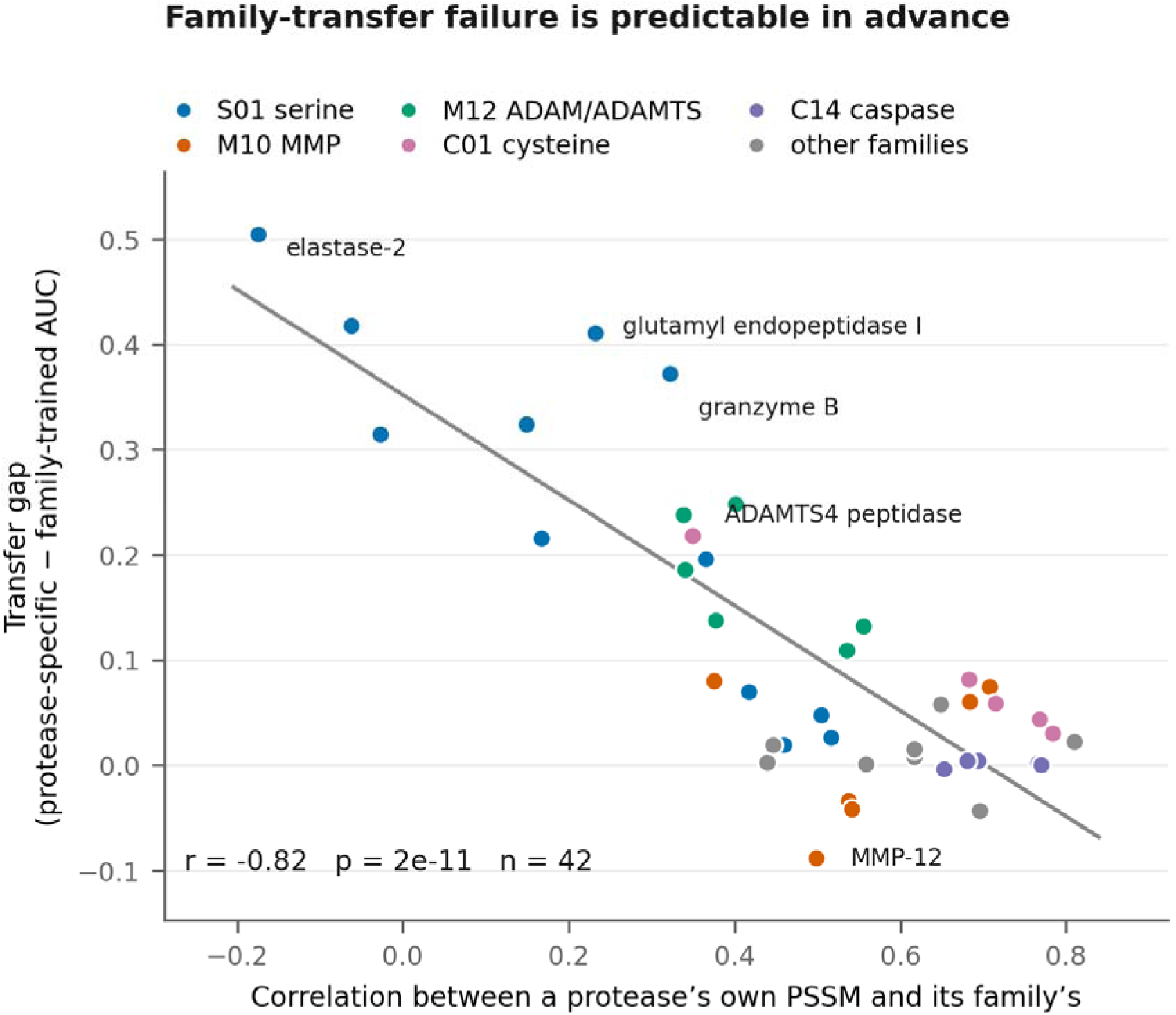
The gap is predictable from the matrix correlation. Transfer gap against the Pearson correlation between a protease’s own scoring matrix and its family’s, with the fitted line (r = −0.824, leave-one-out Q² = 0.651).

**Table 2.** Scoring matrix against a published ESM-2 token classifier on identical folds. Four proteases at five folds each, 2.44 million scored positions, under the published label alignment. Δ is matrix minus tool; intervals are a paired bootstrap over substrate proteins. p@10 is precision in the top ten predictions, and the final column the list depth required to reach 10% recall.

| protease | tool AUC | PSSM AUC | Δ AUC [95% CI] | tool AP | PSSM AP | Δ AP [95% CI] | p@10 tool / PSSM | 10% recall tool / PSSM |
|---|---|---|---|---|---|---|---|---|
| cathepsin S | 0.813 | **0.915** | **+0.102** [+0.082, +0.122] | **0.105** | 0.079 | **-0.026** [-0.041, -0.012] | **0.38** / 0.18 | **173** / 327 |
| MMP-2 | 0.838 | **0.927** | **+0.088** [+0.076, +0.100] | **0.130** | 0.098 | **-0.032** [-0.046, -0.019] | **0.60** / 0.12 | **125** / 248 |
| glutamyl endopeptidase I | 0.896 | **0.956** | **+0.060** [+0.051, +0.069] | **0.179** | 0.127 | **-0.052** [-0.065, -0.039] | **0.48** / 0.04 | **197** / 456 |
| trypsin | 0.882 | **0.959** | **+0.077** [+0.072, +0.082] | **0.228** | 0.163 | **-0.065** [-0.074, -0.056] | **0.62** / 0.20 | **706** / 1,721 |

**Table 3.** Temporal holdout against a size-matched random reference. Models trained on sites present in MEROPS 12.0 and tested on those added since, beside a reference trained on a random subset of the pooled sites of identical size and tested on a random held-out set of identical size, over 25 draws. The gap is the reference AUC minus the temporal AUC.

| protease | train (2017) | added since | temporal AUC | random reference | gap |
|---|---|---|---|---|---|
| MMP-12 | 183 | 81 | 0.536 | 0.736 | **+0.200** |
| pepsin A | 351 | 551 | 0.675 | 0.784 | **+0.109** |
| trypsin 1 | 19,398 | 1,233 | 0.895 | 0.964 | **+0.068** |
| 20S proteasome | 335 | 258 | 0.564 | 0.619 | **+0.055** |
| thermolysin | 1,657 | 2,248 | 0.897 | 0.894 | **−0.004** |

Simpler quantities do not substitute for it. Of six candidate predictors of the gap, the matrix correlation is the strongest, and the contrast among the others is informative in itself (Table 4). Divergence of a protease’s P1 preference from its family’s predicts the gap at r = +0.765, whereas the *entropy* of its own P1 preference, which measures how promiscuous the enzyme is, predicts nothing at all (r = +0.128, p = 0.42). What matters is not whether a protease is specific but whether it is specific in the same way as its relatives.

**Table 4.** Candidate predictors of the transfer gap, across 42 proteases.

| predictor | r with gap | p |
|---|---|---|
| own-matrix vs family-matrix correlation | **−0.824** | 2.0 × 10<sup>−11</sup> |
| P1 Jensen–Shannon divergence from family | +0.765 | 3.5 × 10□□ |
| number of family members | +0.633 | 6.9 × 10□□ |
| family training sites | +0.557 | 1.3 × 10□□ |
| P1 entropy of the protease itself | +0.128 | 0.42 |
| the protease's own training sites | +0.013 | 0.94 |

The relationship is not carried by one family. Excluding each of A01, C01, C14, M10, M12, S08 and S26 in turn leaves r between **−0.810 and −0.868** and the slope between −0.496 and −0.538. Excluding S01 is the single exception, taking r to −0.549 on the remaining 30 proteases, and is reported as a limitation in §4.7.

The practical value lies in how little data the estimate requires, although this holds only once the line has been refitted. A matrix constructed from five sites is noisy, noise attenuates its correlation with the family matrix toward zero, and because the slope is negative, attenuation inflates the predicted gap. Applying the full-data line to a 20-site estimate costs a mean of 0.153 AUC. Refitting at the relevant sample size (Figure 4) gives a leave-one-protease-out error of **0.090 AUC from five sites** and 0.075 from twenty, against the median of **50** sites that §3.7 identifies as the point at which a protease-specific model becomes worth training. The threshold of 150 sites in §2.4 is the criterion for entering a protease into this analysis and not an estimate of the data a model requires; the latter was not measured.

**Figure 4.**
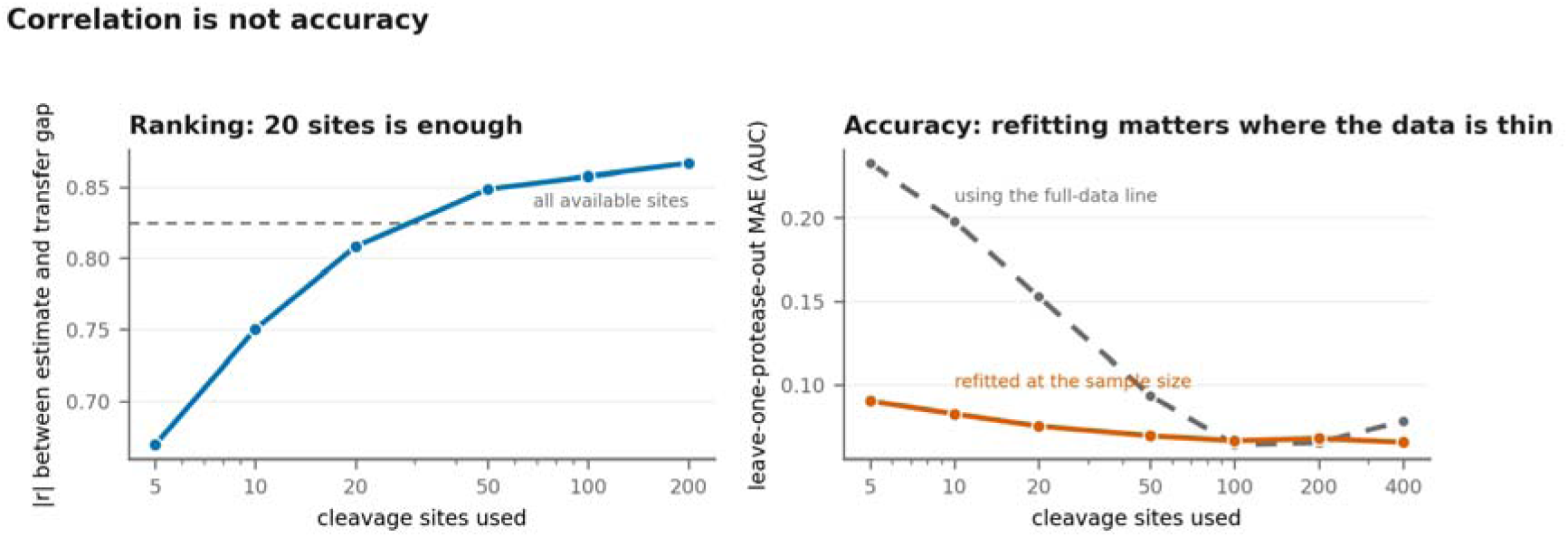
Correlation is not accuracy. Left: rank correlation between a subsampled estimate and the full-data gap, by sample size. Right: absolute error of the predicted gap, with and without refitting the line at the user’s sample size. Ranking saturates by 20 sites; accuracy requires the refit.

The failure rate of the estimate is reported in the direction that matters. At five sites, **31% of estimates miss by more than 0.10 AUC** and **21% err optimistically**, promising a user that the family model will perform better than it does, which is the error that leads to a family-trained model being adopted and subsequently failing. The line was fitted on 42 proteases with 25 subsample draws each; the leave-one-protease-out structure accounts for the repeated draws, and the effective sample size is 42 rather than 1,050.

Two figures are reported because the 42 proteases are not independent: 12 belong to S01, 6 to M10, 6 to M12, 5 to C01 and 5 to C14. Holding out the whole MEROPS family rather than a single protease gives **0.104** at five sites and 0.092 at twenty. The first figure applies where the family of interest is among those characterised here, and the second where extrapolation to an unrepresented family is required. The leave-one-family-out calibration is given in full in Table S6, and Table S8 records every claim withdrawn during this work.

### 3.7 How much protease-specific data is needed

Comparing a protease-specific model trained on *n* subsampled sites against the family model on the same held-out fold, the median crossover occurred at **50 sites** among the proteases that cross (Figure 5). Six of 42 cross from the first five sites, these being the proteases for which family-level data confers no benefit. Eleven of 42 never cross within the data available. The curve terminates once *n* exceeds the training sites available for a protease, so only three of those eleven were evaluated as far as 400 sites, and the reported median is a lower bound for the censored group.

**Figure 5.**
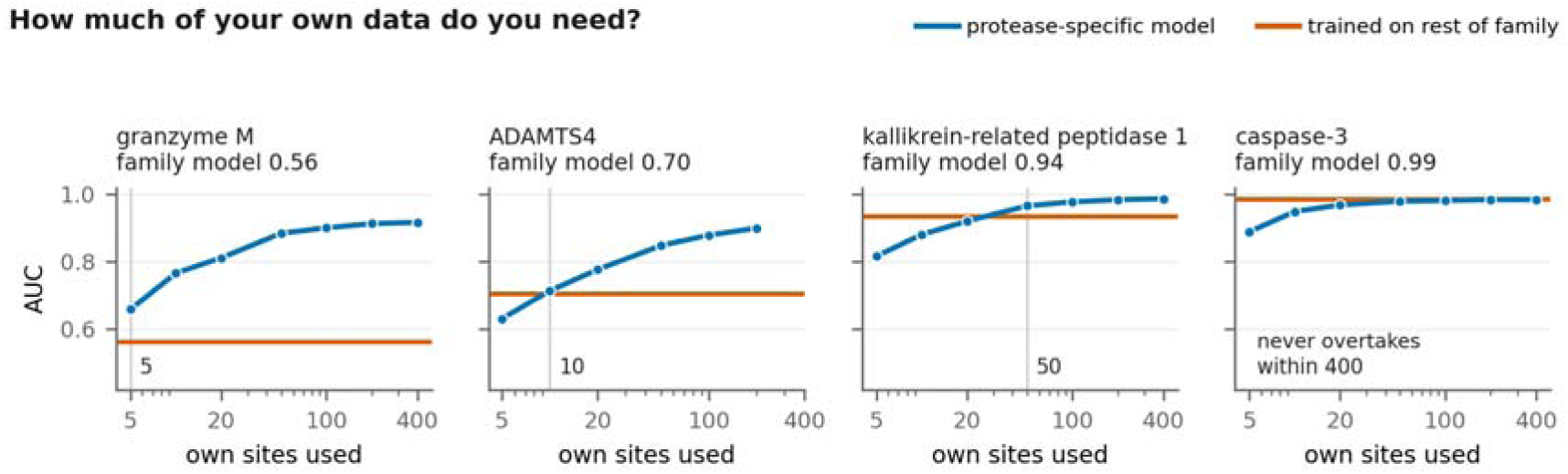
Protease-specific data required to surpass the family model. AUC of a protease-specific model trained on *n* subsampled sites against the family model on the same held-out fold. Median crossover 50 sites; six proteases cross from the first five.

The median conceals a usable decision rule, because the crossover is itself predicted by the quality of the family model (Table 5). Where the family-trained model attains an AUC below 0.70, the median crossover is **5 sites**; between 0.70 and 0.85 it is **35**; above 0.85 it is **100**. The ordering is strong: crossover correlates with the diagnostic of §3.6 at Spearman **+0.905** and with the transfer gap at **−0.805**.

**Table 5.** Protease-specific sites required to overtake the family model, by the quality of that model. Crossover is the smallest subsample size at which the protease-specific model exceeds the family model on the same held-out fold; medians are over the proteases in each band that cross at all.

| family-trained AUC | proteases | of which cross | median crossover |
|---|---|---|---|
| below 0.70 | 10 | 9 | 5 sites |
| 0.70 to 0.85 | 10 | 8 | 35 sites |
| above 0.85 | 22 | 14 | 100 sites |

This unites the two halves of the paper. The same quantity that predicts how much a borrowed model costs also predicts how much of a user’s own data is needed to beat it, so a single estimate from five cleavage sites answers both questions.

### 3.8 The apparent ranking of the two methods depends on the metric

A published ESM-2 token classifier was retrained on the folds used here, under its own protocol and its better hyperparameter setting, and compared on identical scored positions across four proteases and five folds, comprising 2.44 million scored positions. The comparison is given in Table 2, and precision against list depth is shown in Figure 6.

**Figure 6.**
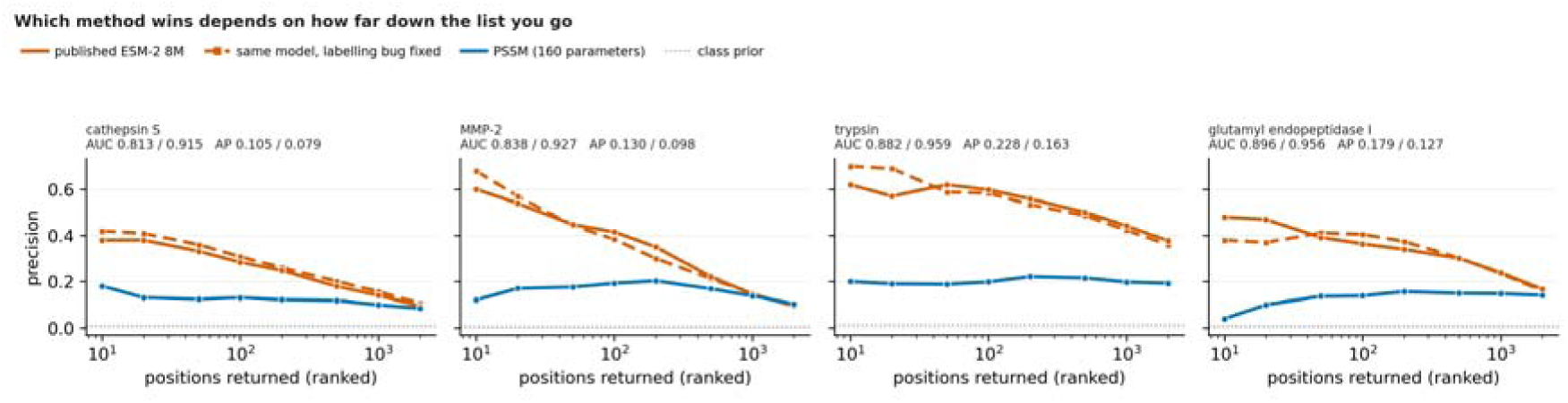
Precision against list depth. For each protease, precision at increasing list depth for the published tool and for the 160-parameter matrix, with the class prior marked. The matrix ranks the full list better and is worse through the depth anyone would act on.

That objection applies to pooled AUC as well, and we report what it costs rather than only raising it for the metric where it is unavoidable. Pooling ranks scores from five differently trained models against each other, and it moves Δ AUC in the matrix’s favour on all four proteases, by **+0.009 to +0.011**: cathepsin S +0.102 pooled against +0.091 as a mean over folds, MMP-2 +0.088 against +0.080, trypsin +0.077 against +0.067, glutamyl endopeptidase +0.060 against +0.049. Two of the four bootstrap intervals above, those of trypsin and glutamyl endopeptidase, exclude the mean-of-folds value of the quantity they bracket, because the interval resamples proteins within the pooled ranking rather than folds. The direction is 4 of 4 under either statistic, so the conclusion does not depend on the choice, although the magnitudes and the intervals do; the mean-of-folds column should accordingly be taken as the conservative one. **All eight intervals exclude zero.** Per-fold variability was higher for the published tool than for the scoring matrix on three of the four proteases, with AUC standard deviations across folds of 0.021, 0.009 and 0.008 for the tool against 0.006, 0.007 and 0.001 for the matrix, whereas on MMP-2 the order reverses, at 0.006 against 0.017. Under the corrected label alignment of the tool, it is the more variable on all four. This is reported because it operates against the stability of the comparator rather than in its favour.

**The scoring matrix attains the higher AUC on 4 of 4 proteases and the lower average precision, precision-at-10 and precision-at-100 on 4 of 4.** Glutamyl endopeptidase illustrates the divergence most clearly. The matrix attains AUC 0.956, a value that would conventionally be reported as strong, while recovering 4% of its top ten predictions against 48% for the tool and requiring 456 predictions to reach a tenth of the sites where the tool requires 197. The AUC column alone therefore supports the opposite conclusion to the one the data support, and the AUC column is what is conventionally reported.

This conclusion holds under both label alignments of the tool (§2.7) and therefore does not depend on which version of that code is scored.

### 3.9 One-to-one balancing of the test set reverses the ranking

The established benchmark evaluates on a test set balanced one-to-one between cleaved and non-cleaved positions.^4^ This balancing might be expected to inflate the reported values, but it does not do so for AUC. AUC is computed over positive–negative pairs and is insensitive to class balance: on the same scores from the same models, it moved by at most **0.0012** between the natural rate and 1:1.

Average precision does change, and it reverses the ranking between the two methods on **4 of 4** proteases. At the natural rate the published tool attains the higher AP on every protease, whereas at the balance used by the benchmark the scoring matrix does so on every protease. The scores, the models and the held-out proteins are identical, and only the negative sampling differs. Since AP is threshold-free, the reversal is a prevalence effect alone.

Accuracy at the natural rate is affected most severely. Maximised over every threshold that each method’s own scores can set, the best achievable margin over a classifier returning no positive prediction at all is **10.8×10**□□, equivalent to eleven correct positions in a hundred thousand. On 3 of the 8 method-by-protease pairs the all-negative classifier is strictly better, with a fourth exactly tied, and the 160-parameter matrix exceeds it on **0 of 4** proteases at any threshold. At 1:1 the same metric reads 0.74–0.94 and appears informative.

The Matthews correlation coefficient, which the established benchmark also reports, behaves between these two extremes. Evaluated at each method’s own best threshold, it reverses on **2 of 4** proteases. The two that do not reverse are near-ties at the natural rate, trypsin at 0.324 against 0.325 and glutamyl endopeptidase at 0.286 against 0.294, so no protease shows the tool clearly ahead once prevalence is corrected. The reversal is therefore weaker in MCC than in average precision, and it is reported here rather than omitted. That a summary metric behaves differently when the prevalence of a dataset is unrepresentative of the deployment setting is an established property;^37^ what is specific to this case is that the benchmark renders prevalence unrepresentative by construction, and that the ranking of the two methods inverts when it does.

### 3.10 The temporal axis costs about what the protease axis costs

The third axis trains on the sites MEROPS held in release 12.0 and tests on those added since, which addresses whether a model remains accurate as the database itself grows. Five proteases carry both ≥150 sites in 2017 and ≥80 added since.

An absolute AUC cannot be placed on the scale of the other two axes, both of which are *differences*. Each protease therefore also gets a **size-matched random reference**: a model trained on a random subset of the pooled sites of exactly the 2017 training size, tested on a random held-out set of exactly the temporal test size, with the same negatives, over 25 draws. Model, training size, test size, negatives and substrate proteins are then all held fixed, and the only remaining difference is *when* the training sites were discovered. Table 3 gives the result.

The median temporal gap is **+0.068**, which is the same order as the protease axis’s +0.058 and thirty times the ladder’s 0.002. The effect is not attributable to training-set size: trypsin gives up 0.068 trained on 19,398 windows, which exceeds a four-fifths ladder fold of its own data, against a ladder spread of 0.0006 on the same protease and the same model. A split costing a hundred times what a substrate-level split costs, on more data, cannot be dismissed as rounding.

This axis has been reported previously and is not presented here as novel. Li and Song construct their independent test set from a later MEROPS release and remove sequences present in release 9.9 or earlier,^4^ and Procleave reports a temporal independent test;^23^ what is added here is the size-matched reference that those evaluations do not include.

One further result is arithmetic rather than biological, and was reported incorrectly in an earlier version of this analysis. Restricting the test set to substrate proteins carrying **no** site for the protease in 2017 changes the AUC by at most 0.00052, but this is because only **7 of 4,371** newly added sites, or 0.16%, lie in a protein that already carried a site for the same protease, and for three of the five proteases the test set does not change at all. The agreement between the two strata therefore reflects their *sizes* rather than their relative difficulty. What it does establish is that in MEROPS the temporal axis lies almost entirely within the protein axis, since the database grows one study at a time and newly added sites arrive in newly added proteins.

The temporal axis nevertheless does not reach the protease axis. A protease absent from the database in 2017 has no 2017 model that could be tested, so the holdout of interest is precisely the one a temporal split cannot construct.

## 4. Discussion

### 4.1 Evaluation effort directed at the less consequential axis

Evaluation practice in sequence-based biology has converged on a single reflex, the control of homology.^18^ That reflex is appropriate for tasks in which the label is a property of the protein. Protease cleavage-site prediction inherited it and has applied it conscientiously, and that effort accounts for a median of 0.002 AUC. Holding out a whole protease changes the same quantity by a median of 0.058 and by up to 0.504.

The ratio requires careful statement, because the two axes are not measured on the same proteases: the ladder was run on the 14 most data-rich proteases and the transfer analysis on 42, of which 10 appear in both. **On those 10, the median transfer gap is 29 times the median ladder spread, and across the full sets it is 26 times.** Comparing a maximum on one axis against a median on the other would yield a considerably larger figure and would not constitute a fair comparison. Twenty-six-fold is the defensible figure for this baseline, and it is sufficient to support the argument.

One qualification belongs here. Both ratios are measured on a 160-parameter window-only model, and §3.1 reports an unsuccessful attempt to extend them. A higher-capacity model does exhibit a larger ladder, but so does a model of equivalent capacity carrying no protein information at all, so the quantity cannot be attributed and no ratio is quoted for it. What this study establishes about the controlled axis, it establishes for models whose inputs are confined to the window.

These results should not be read as indicating that evaluation hygiene is unimportant. The contrary conclusion follows: hygiene is sufficiently important that it should be directed at the axis that alters the reported value.

### 4.2 Why the prevailing design cannot detect it

A design that trains one model per protease provides no position at which a protease-level holdout could be applied. The design is appropriate where a protease has sufficient data, and ProsperousPlus states the scaling problem explicitly before addressing it with a platform on which predictors can be constructed.^27^ That response is appropriate, and it leaves two questions open: whether a protease-specific model is necessary, and how much data is required before it outperforms a family-trained one. The present study addresses both: the first from five sites, and the second at a median of fifty.

What such a design cannot do is evaluate itself. Two reviews published seven years apart list the open problems of the field as learners, features and data.^4,17^ Neither identifies an evaluation axis, which constitutes the strongest available evidence that the omission is structural rather than inadvertent.

### 4.3 A diagnostic rather than a solution

This study does not solve protease transfer, and the direction a solution would take is indicated in §3.3: a frozen 650M-parameter language model loses almost as much on transfer as a 160-parameter matrix, and on three of four proteases loses the same amount to within 0.03, so the deficiency is not principally representational. What would be required is a model that takes the **protease** as an input, whether as sequence, as structure or as a specificity profile, rather than one trained separately for each protease. None of the tools examined here does so. The closest approach in the literature proceeds in the opposite direction, and the contrast is informative. PhageScout derives the specificity of a protease de novo from a substrate phage-display screen rather than from a database, so that a poorly characterised enzyme can be scored at all, and reports AUC 0.756–0.787 from the phage-derived matrix alone.^24^ This constitutes an experimental answer to the same problem, but it does not remove the need to establish, *before* the experiment is performed, whether a family-trained model would have sufficed.

The gap is meanwhile predictable at low cost. Five cleavage sites lie well within the yield of a single specificity-profiling experiment. Proteome-derived peptide libraries (PICS) report hundreds to over a thousand cleaved peptides per protease,^38^ including 845 for cathepsin L in one study^39^ and 799 for a snake-venom metalloprotease in another,^40^ and multiplex substrate profiling assays a synthetic library of physicochemically diverse peptides against the enzyme in a single run.^41,42^ Positional-scanning combinatorial libraries are more directly relevant still, since they return not cleavage sites but the subsite preference itself,^2^ which is the quantity the present diagnostic reconstructs *from* sites; where such an experiment has been performed, the five sites are not required. The resulting estimate carries a mean absolute error of 0.090 AUC, against the median of 50 sites at which a protease-specific model surpasses its family-trained counterpart (§3.7).

### 4.4 AUC is the wrong primary metric at this prevalence

At a prevalence of 0.3–1.1%, AUC is favourable to every method, and the established benchmark does not evaluate at that prevalence. That precision–recall is the informative view under imbalance of this magnitude, and that accuracy and F-score are inflated by it, are established results in the methodology literature.^43,44^ What the present study adds is that the choice of metric determines which of two specific published methods is ranked higher. One-to-one balancing leaves AUC unaffected, because AUC is a ranking statistic; what it alters is average precision, which reverses the ranking on all four proteases tested. The consequence is substantive: on identical folds and identical scored positions, a 160-parameter matrix attains the higher AUC on 4 of 4 proteases while performing substantially worse throughout the range in which predictions would be acted upon.

Reporting average precision beside its class prior, together with precision at a usable list depth, is therefore not a stylistic preference but the difference between two opposite conclusions drawn from the same two models.

### 4.5 What determines whether a family transfers

The variation across families is not random, and its structure is biologically interpretable. Families whose members agree on the residue they cleave transfer almost perfectly: the five C14 caspases have a median gap of **+0.002**, and their P1 preferences diverge from the family consensus by a Jensen–Shannon divergence of only 0.033, since essentially all of them cleave after aspartate. Families whose members disagree do not transfer: the 12 S01 serine proteases have a median gap of **+0.265** and a median P1 divergence of 0.714, trypsin cleaving after basic residues and glutamyl endopeptidase after acidic ones.

The discriminating property is divergence within the family, not promiscuity of the individual enzyme. The six M10 matrix metallopeptidases are the most promiscuous group in the set, with a median P1 entropy of 3.73 bits against 0.16 for the caspases, yet they transfer well (median gap +0.013) because they are promiscuous in the same way as one another. This is why P1 entropy alone predicts nothing (§3.6) while divergence from the family predicts a great deal, and it gives the diagnostic a mechanistic reading: the matrix correlation measures whether an enzyme’s relatives recognise what it recognises, which is the property that determines whether their data is of any use.

The practical consequence is that family membership is the wrong unit for deciding whether to borrow a model. Two proteases in the same MEROPS family may be interchangeable or useless to each other, and the family name does not distinguish the cases.

### 4.6 Scope of the conclusions

These results support the conclusion that within-protease ranking has saturated to the point at which a 160-parameter matrix is competitive with a fine-tuned language model on AUC. They do **not** support the conclusion that a scoring matrix outperforms deep learning, since on the metric of practical relevance it is inferior on all four proteases. The findings concern the evaluation rather than the models.

### 4.7 Limitations

- **The relationship depends substantially on the S01 family.** r falls from −0.824 to −0.549 when it is excluded (n = 30).
- **Negatives are assumed non-cleaved.** MEROPS is incomplete, and complementary resources annotate termini and cleavage events that it does not hold.^45^ This biases every method identically, so it affects absolute values rather than rankings.
- **The temporal axis rests on five proteases** (§3.10). Its gap is referenced against a size-matched random split rather than against a published within-protease value, this being the only comparison that holds training size, test size and negatives fixed. It is not the same quantity as either of the other two axes and is reported beside them rather than pooled with them. In MEROPS it also lies almost entirely within the protein axis, only 0.16% of newly added sites falling in a protein that already carried one for the same protease.
- **The ladder could not be measured for a protein-aware model (§3.1).** A frozen ESM-2 150M probe on nine proteases shows a spread 2.4 times that of a matched window-only control, and an uninformative control of the same dimension as the probe shows one 6.1 times larger again, so the statistic is confounded with capacity and the comparison is uninterpretable as it stands. The consequence is a limit on scope rather than on the result: the median of 0.002 AUC in §3.1 stands for the window-only model on which it is measured, and no claim is made regarding predictors built on protein-level descriptors.
- **The comparison covers four proteases and one published tool**, whose language model is ESM-2 at 8M parameters, the smallest in the family. That tool was additionally developed for a different regime, its own datasets comprising MEROPS substrates skewed toward short sequences, since its stated problem is peptide-drug degradation.
- **The ESM transfer control has n = 4**, with data-starved family models. It refutes the baseline-artefact objection but does not establish a general result concerning language models.
- **Correcting the label off-by-one in the published tool is close to neutral.** At five folds it raises cathepsin S by +0.046 AUC and lowers MMP-2, trypsin and glutamyl endopeptidase, for a mean of −0.001 over the twenty folds run under both alignments. Both alignments are reported because a results table does not indicate which was used.

### 4.8 Recommendations

1. **Report a protease-level holdout** alongside the substrate-level one. It requires no computation beyond the retraining that a per-protease design already performs.
2. **Report average precision with its class prior**, together with precision at a usable list depth. AUC alone inverts the practical conclusion in the comparison reported here.
3. **Distribute the diagnostic with the tool**, so that the decision to adopt a family-trained model does not require this relationship to be re-derived from 42 proteases.

## 5. Conclusions

The evaluation axis for which protease cleavage-site prediction controls, substrate homology, is worth a median of 0.002 AUC on these data for a window-only model. The axis for which it does not control, and structurally cannot, is worth up to 0.504. The second axis is predictable in advance from as few as five protease-specific cleavage sites, with a mean absolute error of 0.090 AUC. At the prevalence a proteome presents, moreover, the metric conventionally reported inverts the practical ranking between a fine-tuned language model and a 160-parameter scoring matrix. Protease-level holdout and prevalence-appropriate metrics are accordingly recommended as reporting standards.

## Associated Content

### Data Availability Statement

Cleavage records came from the MEROPS substrate table^28^ (Substrate_search.txt, retrieved 8 October 2026 from the current_release directory of the EBI FTP site). Protein sequences came from UniProt.^29^ The planned Zenodo deposit (https://doi.org/10.5281/zenodo.24985617) includes the analysis code, fold definitions, intermediate result files, verification suite and standalone diagnostic. The diagnostic is a single standard-library Python script with a 478 KiB table of family matrices, requiring neither MEROPS nor this repository to run.

The comparison of §3.8 retrains a third-party predictor.^25^ That repository carries **no licence**, so it is not redistributed here; our wrappers, fold definitions and the per-residue scores they produce are included, and the upstream repository must be obtained from its authors to repeat the retraining from scratch.

### Supporting Information

Tables S1–S8 covering substrate grouping and matched controls, per-protease transfer gaps, family model comparisons, diagnostic calibration by sample size, performance across database releases and a log of withdrawn claims (PDF)

## Author Information

### Author Contributions

A.B.M. designed the study, directed the analyses, verified the reported values against the code and data, and revised the manuscript.

## Acknowledgments

Computations were performed on the Explorer cluster of Northeastern University Research Computing. The author thanks the MEROPS curators for maintaining a freely downloadable substrate table, without which neither evaluation axis could be measured.

The author used generative AI during code development and review, verification, and manuscript drafting and revision (§2.8). The author takes sole responsibility for the work.

## Notes

The author declares no competing financial interest.

## TOC graphic

Drawn at the ACS size of 3.25 × 1.75 inches at 600 dpi by code/figure_toc.py. It reduces Figure 1 to the single comparison: substrate homology, the axis controlled for, at a median of 0.002 AUC, against protease identity, the axis never held out, at a median of 0.058 and a maximum of 0.504. The maximum is drawn as a whisker rather than a second bar, because two filled bars on one row read as two categories at this size. Its numbers come from the same result files as Figures 1 and 2, so it cannot drift away from the text.

