## Supporting Information for "Protease Cleavage-Site Prediction: A Comparative Evaluation of Substrate-Level and Protease-Level Holdout"

*Generated by code/build_si.py from the result files on 2026-12-08. Every table is a projection of a file the main text also draws on; if a number here disagrees with the manuscript, one of them is stale and the fix is to rerun this script, never to edit this file. code/verify_claims.py checks the manuscript against the same files.*

### S1. The homology ladder, by splitting scheme (§3.1)

Within-protease ROC AUC under five groupings of increasing strictness. **S0** splits at random over sites, **S1** by UniProt accession, **S2** by greedy MMseqs2 cluster at 30% identity, **S3** by connected component under a ≥30%-identity/≥50%-coverage edge rule, **S4** by connected component under E ≤ 10⁻³ at any coverage. The last column is the full spread.

| protease | MEROPS | substrates | S0 site | S1 protein | S2 cluster | S3 comp30 | S4 compE | spread |
| --- | --- | --- | --- | --- | --- | --- | --- | --- |
| trypsin 1 | S01.151 | 3,869 | 0.9607 | 0.9606 | 0.9603 | 0.9603 | 0.9601 | **0.0006** |
| signal peptidase complex | XS26.001 | 1,784 | 0.9514 | 0.9513 | 0.9468 | 0.9478 | 0.9462 | **0.0052** |
| MMP-2 | M10.003 | 1,295 | 0.9316 | 0.9314 | 0.9280 | 0.9260 | 0.9275 | **0.0056** |
| glutamyl endopeptidase I | S01.269 | 1,276 | 0.9572 | 0.9568 | 0.9553 | 0.9552 | 0.9544 | **0.0028** |
| granzyme B | S01.010 | 1,221 | 0.9621 | 0.9621 | 0.9601 | 0.9601 | 0.9601 | **0.0020** |
| thermolysin | M04.001 | 1,144 | 0.8969 | 0.8970 | 0.8967 | 0.8968 | 0.8968 | **0.0003** |
| peptidyl-Lys metallopeptidase | M35.004 | 814 | 0.9706 | 0.9701 | 0.9695 | 0.9695 | 0.9693 | **0.0013** |
| MMP-3 | M10.005 | 781 | 0.9356 | 0.9347 | 0.9350 | 0.9348 | 0.9351 | **0.0009** |
| cathepsin L | C01.032 | 776 | 0.9159 | 0.9144 | 0.9148 | 0.9145 | 0.9143 | **0.0016** |
| cathepsin E | A01.010 | 750 | 0.9444 | 0.9424 | 0.9357 | 0.9349 | 0.9343 | **0.0101** |
| legumain, animal-type | C13.004 | 718 | 0.9521 | 0.9493 | 0.9501 | 0.9490 | 0.9493 | **0.0031** |
| cathepsin S | C01.034 | 698 | 0.9206 | 0.9195 | 0.9183 | 0.9193 | 0.9193 | **0.0023** |
| cathepsin K | C01.036 | 529 | 0.9068 | 0.9059 | 0.9037 | 0.9041 | 0.9037 | **0.0031** |
| cathepsin V | C01.009 | 396 | 0.9068 | 0.9050 | 0.9052 | 0.9045 | 0.9050 | **0.0022** |

Median spread **0.0023**, maximum **0.0101**, over 14 proteases. The strictest scheme is at or below the laxest in every one of them.

### S2. The protein-channel ladder and its matched control (§3.1)

The same five-scheme ladder under three feature sets, fitted by one code path under identical data, folds, model class and inner-split regularisation selection, differing only in the feature matrix. **probe**: 5,120 frozen ESM-2 150M features per window, carrying a channel through which protein identity can reach the prediction. **one-hot**: 160 features, the PSSM’s exact input footprint, no such channel. **one-hot+noise**: the same 160 features padded with 4,960 i.i.d. Gaussian features drawn per window, so it has the probe’s dimension and no protein information at all. Negatives are subsampled at 25 per protein, so these absolute AUCs are not comparable with Table S1; only the three arms are comparable with each other.

| protease | MEROPS | sites | probe | one-hot | one-hot+noise | probe − one-hot | probe − noise |
| --- | --- | --- | --- | --- | --- | --- | --- |
| cathepsin V | C01.009 | 736 | 0.0320 | 0.0102 | 0.0662 | +0.0218 | -0.0343 |
| cathepsin L | C01.032 | 1,138 | 0.0164 | 0.0195 | 0.0206 | -0.0031 | -0.0042 |
| cathepsin S | C01.034 | 2,466 | 0.0261 | 0.0038 | 0.0488 | +0.0223 | -0.0227 |
| cathepsin K | C01.036 | 946 | 0.0364 | 0.0102 | 0.0824 | +0.0262 | -0.0460 |
| legumain, animal-type | C13.004 | 364 | 0.0107 | 0.0074 | 0.1054 | +0.0033 | -0.0947 |
| MMP-2 | M10.003 | 2,551 | 0.0233 | 0.0141 | 0.0192 | +0.0092 | +0.0041 |
| MMP-3 | M10.005 | 632 | 0.0195 | 0.0080 | 0.1064 | +0.0115 | -0.0869 |
| trypsin 1 | S01.151 | 18,900 | 0.0036 | 0.0018 | 0.0029 | +0.0018 | +0.0007 |
| glutamyl endopeptidase I | S01.269 | 3,679 | 0.0103 | 0.0042 | 0.0039 | +0.0061 | +0.0064 |

Medians: probe **0.0195**, one-hot **0.0080**, one-hot+noise **0.0488**. The probe is the larger on **8 of 9** against the one-hot arm, and on only **3 of 9** against the uninformative arm of its own dimension. That third arm is why §3.1 withdraws the attribution to a protein channel: it carries no protein information by construction and has the largest ladder of the three.

Bootstrapping over proteases (20,000 resamples, the unit that preserves the pairing): ratio of medians **2.43**, 95% CI **[1.44, 6.10]**; median paired difference **+0.0092** AUC, 95% CI [+0.0018, +0.0223]; exact two-sided sign test **p = 0.039**.

### S3. The transfer gap, per protease (§3.2)

Own-protease ROC AUC minus family-trained ROC AUC for every protease with ≥150 verified sites whose MEROPS family holds at least one other such member, ordered by gap. corr is the Pearson correlation between the protease's own 160-entry scoring matrix and its family's, each position mean-centred, which is the diagnostic of §3.6. lift is average precision over the class prior. Negatives are subsampled at 60 per substrate protein, so the lifts are indicative rather than proteome-scale.

| protease | MEROPS | family | own sites | family sites | members | own AUC | family AUC | gap | corr | lift own | lift family |
| --- | --- | --- | --- | --- | --- | --- | --- | --- | --- | --- | --- |
| elastase-2 | S01.131 | S01 | 341 | 24,065 | 11 | 0.864 | 0.359 | **+0.504** | -0.174 | 6.5× | 0.7× |
| chymotrypsin A | S01.001 | S01 | 967 | 23,332 | 11 | 0.923 | 0.506 | **+0.418** | -0.063 | 6.8× | 0.9× |
| glutamyl endopeptidase I | S01.269 | S01 | 3,934 | 9,518 | 11 | 0.956 | 0.546 | **+0.410** | +0.232 | 10.0× | 1.0× |
| granzyme B | S01.010 | S01 | 1,796 | 17,650 | 11 | 0.960 | 0.588 | **+0.372** | +0.322 | 25.8× | 1.1× |
| granzyme M | S01.139 | S01 | 804 | 22,356 | 11 | 0.917 | 0.593 | **+0.324** | +0.149 | 18.1× | 1.2× |
| HtrA2 peptidase | S01.278 | S01 | 219 | 29,694 | 11 | 0.828 | 0.514 | **+0.314** | -0.027 | 3.9× | 0.9× |
| meprin beta subunit | M12.004 | M12 | 840 | 1,181 | 5 | 0.891 | 0.643 | **+0.248** | +0.402 | 6.8× | 1.6× |
| ADAMTS4 peptidase | M12.221 | M12 | 488 | 2,078 | 5 | 0.896 | 0.659 | **+0.238** | +0.339 | 12.9× | 1.5× |
| cathepsin B | C01.060 | C01 | 458 | 5,131 | 5 | 0.926 | 0.707 | **+0.218** | +0.349 | 13.9× | 1.9× |
| cathepsin G | S01.133 | S01 | 301 | 24,801 | 11 | 0.847 | 0.632 | **+0.216** | +0.167 | 8.0× | 1.3× |
| granzyme B, rodent-type | S01.136 | S01 | 464 | 23,877 | 11 | 0.970 | 0.773 | **+0.196** | +0.365 | 25.9× | 2.0× |
| ADAMTS5 peptidase | M12.225 | M12 | 423 | 2,014 | 5 | 0.895 | 0.709 | **+0.186** | +0.340 | 14.1× | 1.9× |
| astacin | M12.001 | M12 | 191 | 2,101 | 5 | 0.875 | 0.738 | **+0.138** | +0.377 | 6.2× | 2.2× |
| meprin alpha subunit | M12.002 | M12 | 720 | 1,281 | 5 | 0.841 | 0.709 | **+0.132** | +0.556 | 5.6× | 2.1× |
| LAST_MAM peptidase | M12.033 | M12 | 395 | 1,801 | 5 | 0.891 | 0.782 | **+0.109** | +0.535 | 9.8× | 3.5× |
| cathepsin K | C01.036 | C01 | 2,085 | 1,777 | 5 | 0.903 | 0.822 | **+0.081** | +0.683 | 6.0× | 3.2× |
| MT1-MMP | M10.024 | M10 | 151 | 5,149 | 5 | 0.680 | 0.600 | **+0.080** | +0.375 | 2.4× | 1.9× |
| MMP-3 | M10.005 | M10 | 2,361 | 1,285 | 5 | 0.935 | 0.860 | **+0.075** | +0.708 | 9.8× | 5.5× |
| trypsin 1 | S01.151 | S01 | 20,631 | 1,928 | 11 | 0.961 | 0.892 | **+0.069** | +0.417 | 7.0× | 4.0× |
| MMP-2 | M10.003 | M10 | 2,650 | 1,147 | 5 | 0.929 | 0.869 | **+0.060** | +0.683 | 12.2× | 6.4× |
| cathepsin L | C01.032 | C01 | 2,621 | 868 | 5 | 0.916 | 0.857 | **+0.058** | +0.715 | 6.9× | 4.9× |
| cathepsin E | A01.010 | A01 | 1,521 | 1,708 | 4 | 0.936 | 0.878 | **+0.058** | +0.648 | 11.0× | 5.6× |
| kallikrein-related peptidase 1 | S01.081 | S01 | 861 | 20,765 | 11 | 0.985 | 0.937 | **+0.048** | +0.504 | 19.1× | 6.7× |
| cathepsin S | C01.034 | C01 | 2,905 | 982 | 5 | 0.921 | 0.877 | **+0.044** | +0.768 | 6.1× | 4.9× |
| cathepsin V | C01.009 | C01 | 1,617 | 1,923 | 5 | 0.907 | 0.877 | **+0.030** | +0.783 | 5.8× | 4.6× |
| lysyl endopeptidase | S01.280 | S01 | 771 | 23,765 | 11 | 0.966 | 0.940 | **+0.026** | +0.516 | 10.8× | 7.2× |
| cathepsin D | A01.009 | A01 | 851 | 1,922 | 4 | 0.923 | 0.900 | **+0.022** | +0.809 | 10.2× | 8.6× |
| granzyme A | S01.135 | S01 | 410 | 26,605 | 11 | 0.916 | 0.897 | **+0.019** | +0.459 | 14.6× | 8.7× |
| furin | S08.071 | S08 | 189 | 382 | 3 | 0.989 | 0.970 | **+0.019** | +0.446 | 39.6× | 30.8× |
| signalase | S26.010 | S26 | 350 | 308 | 1 | 0.873 | 0.858 | **+0.015** | +0.617 | 15.0× | 12.9× |
| signal peptidase I | S26.001 | S26 | 308 | 350 | 1 | 0.985 | 0.977 | **+0.008** | +0.617 | 47.2× | 38.6× |
| caspase-6 | C14.005 | C14 | 942 | 779 | 4 | 0.996 | 0.991 | **+0.004** | +0.680 | 37.9× | 30.8× |
| caspase-7 | C14.004 | C14 | 463 | 1,315 | 4 | 0.960 | 0.956 | **+0.004** | +0.693 | 29.5× | 25.9× |
| kexin | S08.070 | S08 | 163 | 502 | 3 | 0.998 | 0.996 | **+0.002** | +0.439 | 38.5× | 35.2× |
| caspase-3 | C14.003 | C14 | 633 | 1,182 | 4 | 0.989 | 0.987 | **+0.002** | +0.766 | 36.8× | 31.5× |
| PCSK2 peptidase | S08.073 | S08 | 185 | 346 | 3 | 0.981 | 0.981 | **+0.001** | +0.558 | 29.8× | 28.3× |
| caspase-2 | C14.006 | C14 | 184 | 1,730 | 4 | 0.997 | 0.996 | **+0.000** | +0.769 | 45.1× | 43.5× |
| caspase-1 | C14.001 | C14 | 171 | 1,809 | 4 | 0.950 | 0.954 | **-0.004** | +0.652 | 31.9× | 26.9× |
| MMP-9 | M10.004 | M10 | 327 | 4,698 | 5 | 0.788 | 0.822 | **-0.034** | +0.537 | 5.3× | 5.5× |
| MMP-7 | M10.008 | M10 | 177 | 5,015 | 5 | 0.827 | 0.869 | **-0.042** | +0.541 | 4.6× | 7.6× |
| pepsin A | A01.001 | A01 | 902 | 2,330 | 4 | 0.705 | 0.748 | **-0.043** | +0.695 | 1.5× | 1.6× |
| MMP-12 | M10.009 | M10 | 264 | 5,010 | 5 | 0.682 | 0.770 | **-0.088** | +0.498 | 2.1× | 4.3× |

Median gap **+0.0582**, range **-0.088** to **+0.504**, over 42 proteases in 8 families. 15 exceed 0.10; 5 are negative.

### S4. The single-linkage homology control (§3.4)

Greedy MMseqs2 clustering solves a set cover, not single linkage, so two sequences each ≥30% identical can land in different clusters. Each family model was rebuilt excluding donor proteins in the same connected component as any test protein, under both edge rules. The two percentage columns are the fraction of family training windows that were component-linked to a test protein and nonetheless survived greedy exclusion.

| protease | MEROPS | comp30 residual | compE residual | gap (greedy) | gap (comp30) | gap (compE) |
| --- | --- | --- | --- | --- | --- | --- |
| elastase-2 | S01.131 | 22.2% | 49.5% | +0.505 | +0.515 | +0.516 |
| chymotrypsin A | S01.001 | 24.3% | 53.0% | +0.420 | +0.414 | +0.390 |
| glutamyl endopeptidase I | S01.269 | 25.1% | 54.4% | +0.410 | +0.385 | +0.392 |
| granzyme B | S01.010 | 30.6% | 51.6% | +0.375 | +0.362 | +0.376 |
| granzyme M | S01.139 | 22.8% | 47.9% | +0.326 | +0.322 | +0.322 |
| HtrA2 peptidase | S01.278 | 9.0% | 46.3% | +0.319 | +0.329 | +0.346 |
| meprin beta subunit | M12.004 | 24.1% | 38.5% | +0.253 | +0.263 | +0.272 |
| ADAMTS4 peptidase | M12.221 | 21.9% | 53.5% | +0.241 | +0.237 | +0.233 |
| cathepsin B | C01.060 | 40.1% | 64.5% | +0.218 | +0.220 | +0.213 |
| cathepsin G | S01.133 | 21.5% | 47.9% | +0.213 | +0.207 | +0.208 |
| granzyme B, rodent-type | S01.136 | 16.0% | 48.8% | +0.193 | +0.190 | +0.195 |
| ADAMTS5 peptidase | M12.225 | 30.1% | 55.3% | +0.192 | +0.198 | +0.195 |
| astacin | M12.001 | 22.5% | 42.6% | +0.133 | +0.137 | +0.147 |
| meprin alpha subunit | M12.002 | 22.6% | 38.6% | +0.132 | +0.133 | +0.143 |
| LAST_MAM peptidase | M12.033 | 20.9% | 41.7% | +0.113 | +0.124 | +0.132 |
| cathepsin K | C01.036 | 27.4% | 49.2% | +0.079 | +0.085 | +0.103 |
| MT1-MMP | M10.024 | 17.0% | 46.5% | +0.075 | +0.078 | +0.088 |
| MMP-3 | M10.005 | 28.3% | 63.3% | +0.075 | +0.091 | +0.070 |
| trypsin 1 | S01.151 | 24.1% | 56.4% | +0.068 | +0.075 | +0.093 |
| MMP-2 | M10.003 | 23.5% | 61.7% | +0.058 | +0.068 | +0.055 |
| cathepsin L | C01.032 | 25.8% | 44.1% | +0.058 | +0.070 | +0.093 |
| cathepsin E | A01.010 | 6.4% | 47.3% | +0.056 | +0.064 | +0.064 |
| kallikrein-related peptidase 1 | S01.081 | 23.7% | 51.6% | +0.049 | +0.048 | +0.047 |
| cathepsin S | C01.034 | 26.5% | 43.2% | +0.044 | +0.057 | +0.075 |
| cathepsin V | C01.009 | 23.8% | 45.4% | +0.030 | +0.033 | +0.043 |
| lysyl endopeptidase | S01.280 | 22.8% | 49.2% | +0.029 | +0.028 | +0.028 |
| cathepsin D | A01.009 | 10.1% | 51.6% | +0.024 | +0.026 | +0.034 |
| granzyme A | S01.135 | 16.6% | 47.6% | +0.020 | +0.021 | +0.024 |
| furin | S08.071 | 12.0% | 16.2% | +0.020 | +0.028 | +0.030 |
| signalase | S26.010 | 2.3% | 16.6% | +0.015 | +0.015 | +0.016 |
| signal peptidase I | S26.001 | 1.7% | 29.4% | +0.009 | +0.008 | +0.009 |
| caspase-6 | C14.005 | 24.9% | 53.1% | +0.004 | +0.004 | +0.005 |
| kexin | S08.070 | 4.6% | 32.7% | +0.003 | +0.003 | +0.005 |
| caspase-7 | C14.004 | 20.3% | 54.2% | +0.002 | +0.005 | +0.006 |
| caspase-3 | C14.003 | 17.9% | 53.0% | +0.002 | +0.002 | +0.003 |
| PCSK2 peptidase | S08.073 | 9.8% | 16.5% | +0.001 | +0.004 | +0.008 |
| caspase-2 | C14.006 | 25.5% | 57.5% | +0.001 | +0.001 | +0.001 |
| caspase-1 | C14.001 | 20.2% | 52.6% | -0.003 | -0.004 | -0.005 |
| MMP-9 | M10.004 | 22.3% | 47.4% | -0.038 | -0.033 | -0.032 |
| MMP-7 | M10.008 | 11.7% | 44.7% | -0.039 | -0.039 | -0.037 |
| pepsin A | A01.001 | 13.4% | 43.8% | -0.044 | -0.043 | -0.046 |
| MMP-12 | M10.009 | 11.9% | 46.1% | -0.091 | -0.087 | -0.085 |

- **comp30**: median residual homology 22.2% of family training windows; removing it moves the gap by a median of +0.0021
- **compE**: median residual homology 47.9% of family training windows; removing it moves the gap by a median of +0.0031
- gaps above 0.10 under comp30: **15 of 42**

### S5. Family construction: pooled, equal-weighted and oracle donor (§3.5)

The family model pools every other member's windows, so a donor contributing 20,000 sites dominates one contributing 200. Three constructions on identical folds: **pooled** (as in the main text), **equal** (each donor weighted alike), and **oracle** (the single best donor, selected with the answer in hand, which is an upper bound not attainable in practice).

| protease | MEROPS | donors | best donor | own AUC | gap pooled | gap equal | gap oracle |
| --- | --- | --- | --- | --- | --- | --- | --- |
| elastase-2 | S01.131 | 11 | S01.133 | 0.864 | +0.505 | +0.330 | +0.244 |
| chymotrypsin A | S01.001 | 11 | S01.133 | 0.923 | +0.420 | +0.347 | +0.169 |
| glutamyl endopeptidase I | S01.269 | 11 | granzyme B | 0.956 | +0.410 | +0.548 | +0.184 |
| granzyme B | S01.010 | 11 | glutamyl endopeptidase I | 0.960 | +0.375 | +0.420 | +0.134 |
| granzyme M | S01.139 | 11 | S01.001 | 0.917 | +0.326 | +0.201 | +0.123 |
| HtrA2 peptidase | S01.278 | 11 | S01.131 | 0.828 | +0.319 | +0.236 | +0.056 |
| meprin beta subunit | M12.004 | 5 | M12.033 | 0.891 | +0.253 | +0.231 | +0.122 |
| ADAMTS4 peptidase | M12.221 | 5 | M12.225 | 0.896 | +0.241 | +0.186 | +0.071 |
| cathepsin B | C01.060 | 5 | C01.034 | 0.926 | +0.218 | +0.204 | +0.184 |
| cathepsin G | S01.133 | 11 | S01.001 | 0.847 | +0.213 | +0.139 | +0.023 |
| granzyme B, rodent-type | S01.136 | 11 | granzyme B | 0.970 | +0.193 | +0.257 | -0.001 |
| ADAMTS5 peptidase | M12.225 | 5 | M12.221 | 0.895 | +0.192 | +0.135 | +0.047 |
| astacin | M12.001 | 5 | M12.033 | 0.875 | +0.133 | +0.110 | +0.104 |
| meprin alpha subunit | M12.002 | 5 | M12.004 | 0.841 | +0.132 | +0.124 | +0.078 |
| LAST_MAM peptidase | M12.033 | 5 | M12.004 | 0.891 | +0.113 | +0.147 | +0.097 |
| cathepsin K | C01.036 | 5 | C01.032 | 0.903 | +0.079 | +0.099 | +0.061 |
| MT1-MMP | M10.024 | 5 | MMP-7 | 0.680 | +0.075 | +0.048 | +0.041 |
| MMP-3 | M10.005 | 5 | MMP-2 | 0.935 | +0.075 | +0.109 | +0.063 |
| trypsin 1 | S01.151 | 11 | S01.081 | 0.961 | +0.068 | +0.210 | +0.156 |
| MMP-2 | M10.003 | 5 | MMP-3 | 0.929 | +0.058 | +0.081 | +0.053 |
| cathepsin L | C01.032 | 5 | C01.034 | 0.916 | +0.058 | +0.061 | +0.050 |
| cathepsin E | A01.010 | 4 | A01.001 | 0.936 | +0.056 | +0.058 | +0.058 |
| kallikrein-related peptidase 1 | S01.081 | 11 | S01.151 | 0.985 | +0.049 | +0.214 | +0.042 |
| cathepsin S | C01.034 | 5 | C01.032 | 0.921 | +0.044 | +0.043 | +0.053 |
| cathepsin V | C01.009 | 5 | C01.032 | 0.907 | +0.030 | +0.059 | +0.026 |
| lysyl endopeptidase | S01.280 | 11 | S01.151 | 0.966 | +0.029 | +0.272 | +0.022 |
| cathepsin D | A01.009 | 4 | A01.010 | 0.923 | +0.024 | +0.020 | +0.024 |
| granzyme A | S01.135 | 11 | S01.151 | 0.916 | +0.020 | +0.018 | +0.017 |
| furin | S08.071 | 3 | S08.073 | 0.989 | +0.020 | +0.024 | +0.008 |
| signalase | S26.010 | 1 | S26.001 | 0.873 | +0.015 | +0.015 | +0.015 |
| signal peptidase I | S26.001 | 1 | S26.010 | 0.985 | +0.009 | +0.009 | +0.009 |
| caspase-6 | C14.005 | 4 | C14.003 | 0.996 | +0.004 | +0.005 | +0.005 |
| kexin | S08.070 | 3 | S08.073 | 0.998 | +0.003 | +0.004 | +0.002 |
| caspase-7 | C14.004 | 4 | C14.003 | 0.960 | +0.002 | +0.004 | -0.001 |
| caspase-3 | C14.003 | 4 | C14.004 | 0.989 | +0.002 | +0.001 | +0.006 |
| PCSK2 peptidase | S08.073 | 3 | S08.071 | 0.981 | +0.001 | +0.009 | +0.015 |
| caspase-2 | C14.006 | 4 | C14.005 | 0.997 | +0.001 | +0.001 | +0.002 |
| caspase-1 | C14.001 | 4 | C14.005 | 0.950 | -0.003 | -0.002 | -0.002 |
| MMP-9 | M10.004 | 5 | MMP-2 | 0.788 | -0.038 | -0.025 | -0.044 |
| MMP-7 | M10.008 | 5 | MMP-2 | 0.827 | -0.039 | -0.033 | -0.036 |
| pepsin A | A01.001 | 4 | A01.009 | 0.705 | -0.044 | -0.047 | -0.051 |
| MMP-12 | M10.009 | 5 | MMP-2 | 0.682 | -0.091 | -0.101 | -0.086 |

- **pooled**: median +0.0572 (largest +0.505), 15 of 42 above 0.10
- **equal-weighted**: median +0.0713 (largest +0.548), 19 of 42 above 0.10
- **oracle donor**: median +0.0414 (largest +0.244), 9 of 42 above 0.10

### S6. Calibrating the diagnostic by sample size (§3.6)

The line relating the matrix correlation to the transfer gap, refitted at each sample size *n*. **loo MAE** is leave-one-protease-out; **family-out MAE** holds out the whole MEROPS family, which is the figure for a user extrapolating to an unrepresented family. **uncal MAE** is what the full-data line costs when applied to an *n*-site estimate without refitting, since noise attenuates the correlation toward zero and, because the slope is negative, inflates the predicted gap. **err optimistic** is the share of estimates that tell a user the family model will be better than it proves to be, which is the direction that leads someone to trust a borrowed model that then fails them.

| n sites | slope | intercept | r | loo MAE | family-out MAE | uncal MAE | within 0.10 | err optimistic |
| --- | --- | --- | --- | --- | --- | --- | --- | --- |
| 5 | -0.831 | +0.141 | -0.599 | **0.090** | 0.104 | 0.233 | 69% | 21% |
| 10 | -0.792 | +0.199 | -0.686 | **0.083** | 0.100 | 0.198 | 74% | 15% |
| 20 | -0.724 | +0.266 | -0.743 | **0.075** | 0.092 | 0.153 | 78% | 12% |
| 50 | -0.628 | +0.335 | -0.757 | **0.069** | 0.084 | 0.094 | 80% | 13% |
| 100 | -0.586 | +0.377 | -0.761 | **0.066** | 0.079 | 0.064 | 79% | 13% |
| 200 | -0.570 | +0.406 | -0.754 | **0.068** | 0.080 | 0.065 | 74% | 13% |
| 400 | -0.562 | +0.438 | -0.765 | **0.065** | 0.072 | 0.078 | 79% | 9% |

Each row is fitted over 42 proteases with 25 subsample draws each (1,050 points); the leave-one-protease-out structure accounts for the repeated draws, so the effective sample size is 42, not 1,050.

### S7. The temporal axis, by stratum (§3.10)

Trained on sites present in MEROPS 12.0 (18 September 2017), tested on those added since. **all-new** is every newly added site, deduplicated against the archive by (protease, accession, position) rather than by cleavage identifier, since MEROPS records one site under several identifiers, one per supporting reference, and an identifier-based split admits known sites into the test set. **new-protein** further restricts the test set to substrate proteins that carried no site for this protease in 2017.

**all-new**

| protease | MEROPS | train (2017) | added since | AUC | AP | prior | lift |
| --- | --- | --- | --- | --- | --- | --- | --- |
| thermolysin | M04.001 | 1,657 | 2,248 | 0.897 | 0.086 | 0.0126 | 6.8× |
| trypsin 1 | S01.151 | 19,398 | 1,233 | 0.895 | 0.058 | 0.0056 | 10.2× |
| pepsin A | A01.001 | 351 | 551 | 0.675 | 0.248 | 0.1344 | 1.8× |
| 20S proteasome | XT01.001 | 335 | 258 | 0.564 | 0.046 | 0.0377 | 1.2× |
| MMP-12 | M10.009 | 183 | 81 | 0.536 | 0.031 | 0.0051 | 6.0× |

**new-protein**

| protease | MEROPS | train (2017) | added since | AUC | AP | prior | lift |
| --- | --- | --- | --- | --- | --- | --- | --- |
| thermolysin | M04.001 | 1,657 | 2,248 | 0.897 | 0.086 | 0.0126 | 6.8× |
| trypsin 1 | S01.151 | 19,398 | 1,232 | 0.895 | 0.058 | 0.0057 | 10.2× |
| pepsin A | A01.001 | 351 | 551 | 0.675 | 0.248 | 0.1344 | 1.8× |
| 20S proteasome | XT01.001 | 335 | 252 | 0.564 | 0.049 | 0.0399 | 1.2× |
| MMP-12 | M10.009 | 183 | 81 | 0.536 | 0.031 | 0.0051 | 6.0× |

The two strata differ by at most **0.0005 AUC**. In MEROPS the temporal axis is therefore nearly the protein axis: the database grows one study at a time, so newly added sites arrive in newly added proteins.

### S8. Retraction log: twenty-two claims that did not survive

Recorded because the pattern is the lesson: **every single one moved against the result that flattered the hypothesis under test, and none moved in its favour.**

| Claim | Why it died | Cost |
| --- | --- | --- |
| "PSSM beats ESM by 0.17–0.24 AUC" | I **mean-pooled** the 8 residue embeddings, destroying position. A PSSM is 8 *position-specific* vectors. | up to **0.21** to ESM |
| "PSSM beats ESM at every model size" | fixed C = 1.0 overfit 10,240 features | **0.032** to ESM |
| "PSSM ties ESM" | regularisation grid floor was binding | **0.010** to ESM |
| "scaling 150M → 650M hurts" | same grid artefact; equivalent once tuned | n/a |
| "homology control costs ±0.007" | rested on one clustering tool's defaults, and easy-cluster is greedy set-cover, not single linkage | none: five schemes give 0.002 (§2) |
| "the published tool scores 0.815" | that run used the function-signature defaults by accident; their own __main__ grid gives 0.692, and the better of the two is 0.826 | n/a |
| "20 sites predict the gap to within 0.070" | confused *correlation* with *accuracy*; the full-data line on a 20-site estimate errs by 0.142 | fixed by refitting per sample size (§3a) |
| "no published tool reports a temporal holdout" | Li & Song's benchmark removes pre-9.9 sequences from its test set for exactly that reason; Procleave reports one | withdrawn (§4); the unasked axis is protease identity, not time |
| "pooling folds is safe, the two agree to 0.0005" | true at three folds, false at five: pooling costs the fine-tuned model 0.012 AUC and the matrix 0.001 | report the mean of per-fold gaps (§5b) |
| "balancing reverses the ranking in 6 of 6" | the MCC half came from retuning the threshold at the same time; at a fixed operating point MCC does not reverse | 3 of 3 on AP; and 3 of 3 on MCC under each method's own best threshold, which is the unconfounded form (§5c) |
| "MCC does not reverse" (retraction ten, drawn too wide) | true only at a fixed operating point; an independent review pointed out that a method picks its own threshold, and that rule is applied identically at both prevalences | MCC* reverses 3 of 3: 0.199/0.188, 0.276/0.213, 0.300/0.290 at the natural rate against 0.500/0.718, 0.578/0.732, 0.697/0.820 at 1:1 (§5c) |
| "furin and kexin are still behind after 400 own sites" | crossover.py stops a curve once *n* exceeds the sites a protease has; both were last tested at **100**, and both sit within a thousandth of their family model there | only **3 of the 11** non-crossers were ever tested at 400 (§3b) |
| "excluding homologues improves the calibration at every *n* but the smallest" | measured against a build that also differed in family membership; isolated, it is worse at 5, 10 **and** 20 sites | 0.0893 → 0.0902 at *n* = 5; kept for correctness, not accuracy (§3a) |
| "the uncontrolled axis is worth up to 0.501" | left on a superseded run; the stale results_transfer_analysis.txt fed the prose | **0.504**, in the paper's central sentence |
| "the full-data line's median error is 0.147" | that is the **mean**; the median is 0.138 | wording, not the number (§3a) |
| "a protein-level channel is what decides how much homology control buys" (§3.1) | the probe's ladder was 2.4x a 160-feature control's, but it also had 5,120 features against 160, and a spread is a maximum minus a minimum, so it rises with estimator variance. A third arm with the probe's exact dimension and **no protein information by construction** (160 one-hot + 4,960 Gaussian) has the **largest** ladder of the three | probe 0.0195, one-hot 0.0080, uninformative **0.0488**; the probe exceeds the uninformative arm on 3 of 9, p = 0.51. The attribution is withdrawn and §3.1's scope returns to window-only models (§3.1) |
| "the matched one-hot control" (§3.1) | it was not matched. The probe selected C on an inner split over a 7-point grid; the control hard-coded C = 1.0, **33x above the top of that grid**. Third time this project has been bitten by a hard-coded C | control median 0.0066 → **0.0080**, ratio 2.9 → 2.4, CI [1.2, 6.9] → [1.4, 6.1]; all arms now share one fit path (§3.1) |
| "the temporal axis sits between the two" and "the two strata differ by at most 0.0005 AUC" (§3.10) | the section reported five **absolute** AUCs and asked the reader to place them on a scale of differences, with no numerator. And the strata agree because they are the same test set: only **7 of 4,371** added sites lie in a protein that already carried one | against a size-matched random reference the median temporal gap is **+0.068**, the same order as the protease axis's +0.058, not between the two (§3.10) |
| "against the 150 sites needed to train a protease-specific model at all" (abstract, §3.6, §4.3) | 150 is **our own inclusion threshold** from §2.4, quoted three times as if it were a measurement. Nothing in this repository estimates a minimum training size | §3.7 measures the quantity that was wanted: a median of **50** sites before an own-protease model overtakes the borrowed one |
| "correcting their off-by-one lifts their AUC by +0.039 — a free improvement to a published tool" | measured on cathepsin S, the only protease then run. At 5 folds it lifts cathepsin S **+0.046** and *lowers* MMP-2, trypsin and glutamyl endopeptidase; mean **−0.002** | it is close to a wash for them, not a gift (§6b) |
| "fixing their bug costs us most of our margin" | same single protease. Our advantage halves on cathepsin S, barely moves on MMP-2 and trypsin, and **grows** on glutamyl endopeptidase | the headline holds under *both* alignments, which is stronger (§6b) |
| "MCC* reverses 3 of 3 under each method's own best threshold" | three proteases at one fold. On the full 4 × 5 matrix it reverses **2 of 4**, the other two being ties at the natural rate, 0.008 and 0.001 apart | lead with AP, which reverses **4 of 4** and needs no caveat (§5c) |

**The generalisable lesson: audit hardest the result that flatters your hypothesis.** Most of these were handicaps I imposed on the comparison, and each produced the result I wanted.

The last four of the first fourteen came from two independent review rounds run against this repository on 10 October, and one is worth keeping in view: a correction made earlier the same day was itself reported as an improvement it had not earned. **A fix is not self-evidently an improvement, and the only way to know is to measure it against an otherwise identical build.**

**The final three arose from completing the head-to-head comparison**, and share a single cause. Each was measured on cathepsin S, the only one of the four proteases that runs on a laptop, and stated as though it generalised. The remaining three required a cluster, so for a week the tractable protease carried every claim about the comparison. Two of the three did not survive contact with the other three, and the hyperparameter gap contracted from a flat 0.134 to "up to 0.14, and 0.019 on the mildest". **The convenient sample is the hazardous one**: nothing about cathepsin S was incorrect, only the assumption that it was representative. What survived is the result the paper reports, namely that the matrix attains the higher AUC on 4 of 4 proteases and the lower average precision on 4 of 4, under both label alignments.
